# Intrinsically Disordered Regions Shape the Conformational Landscape of Transcription Factor Homo-oligomerization on DNA

**DOI:** 10.64898/2026.12.10.772252

**Authors:** Michael Povolotskii, Hiddai Oren, Oren Ram, David B. Lukatsky

## Abstract

Transcription factors (TFs) regulate gene expression by binding to genomic DNA, with most binding events *in vivo* occurring outside consensus motifs. TF homo-oligomerization is a major biophysical mechanism governing consensus and nonconsensus TF-DNA recognition. Using AlphaFold 3 modeling of full-length Smad1 and Smad4 homotetramers bound to 2,746 genomic DNA sequences, combined with statistical-mechanics analysis of in vivo binding data, we investigate the conformational landscape of DNA-mediated TF homo-oligomerization. Both homotetramers strongly bend DNA, yet only Smad1 adopts two coexisting conformations, with and without 3D domain swapping of N-terminal α1 helices. Domain swapping occurs for a larger fraction of GC-poor than GC-rich sequences. This GC-dependence parallels two distinct *in vivo* binding modes of Smad1: k-mer specificity and poly(A)/poly(T) tracts in GC-poor regions, versus local GC-content and gapped repeats in GC-rich regions. Chimeric constructs show that the intrinsically disordered linker regulates this conformational selection indirectly: replacing the Smad1 linker with that of Smad4 halves the fraction of DNA sequences yielding domain swaps and nearly abolishes the GC-content sensitivity of swapping. We predict that the DNA sequence specificity of TFs and the effect of intrinsically disordered regions on TF oligomerization are tightly linked to organize DNA for transcription.

**Graphical Abstract:** 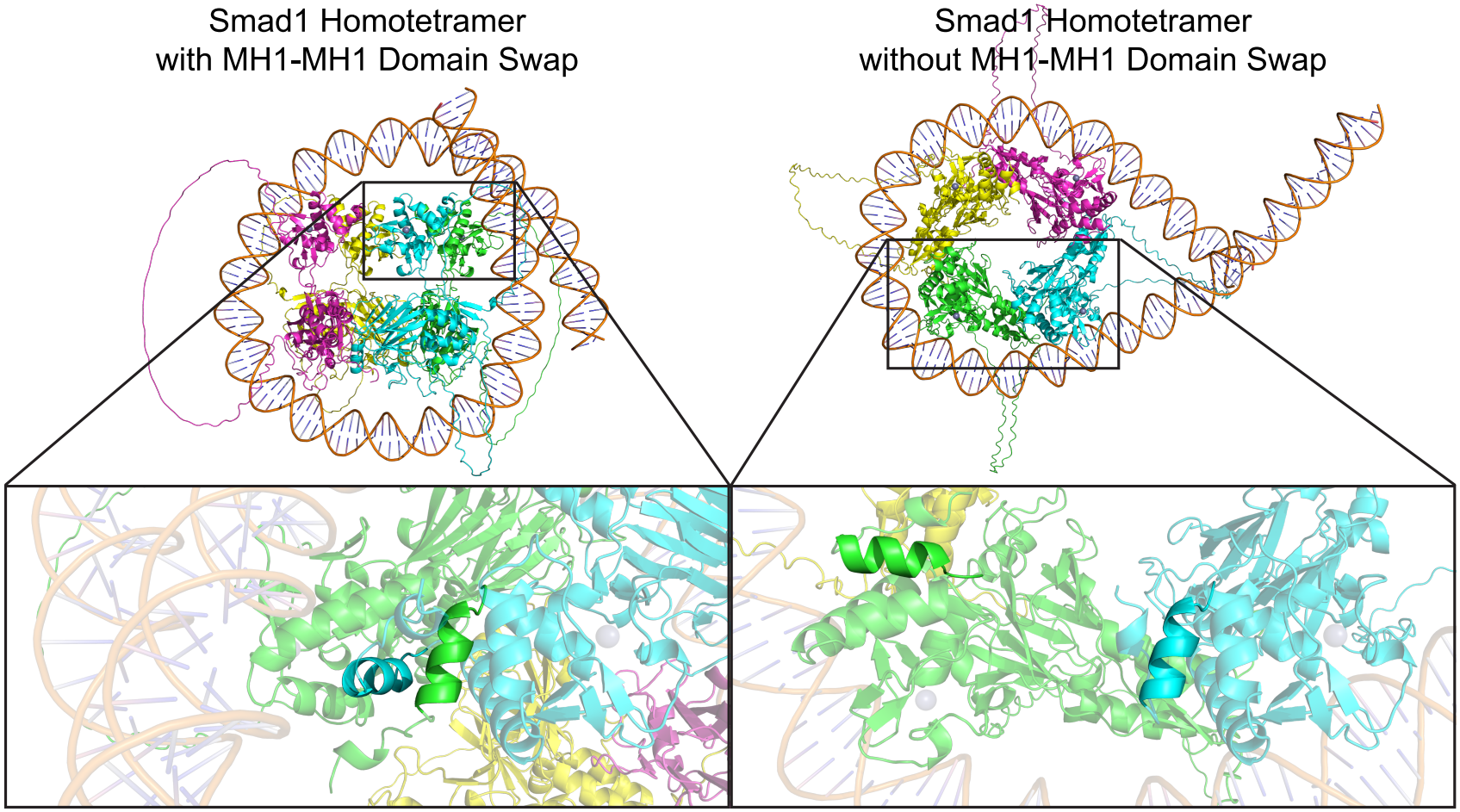

## Introduction

Transcription factors (TFs) regulate gene expression and shape the chromatin landscape by binding to genomic DNA [1–9]. High-throughput methods, such as chromatin immunoprecipitation followed by massively parallel sequencing (ChIP-seq), have enabled the genome-wide mapping of TF-DNA interactions [10–16]. These maps reveal that the vast majority of TF-DNA binding events occur outside of canonical, highly specific consensus motifs [10,11,17]. Despite decades of research into specific TF-DNA recognition, the molecular mechanisms of this nonconsensus binding remain poorly understood [17–27].

We have previously demonstrated the importance of TF-DNA recognition beyond these consensus motifs [28–34]. In particular, we showed that sequence-dependent TF-DNA recognition *in vivo* is governed by three major features: local GC-content, short nucleotide sequences of length *k* (*k*-mers), and short tandem repeats (STRs) [34], a finding corroborated by independent studies [35,36].

A major biophysical mechanism that dictates nonconsensus TF-DNA binding is TF homo-oligomerization. By assembling into multimeric complexes, TFs multiply the number of their DNA-binding interfaces, generating the multivalent cooperativity required to stably engage low-affinity, non-consensus DNA sequences [37,38]. Recent proteome-wide AlphaFold 2 modeling [39] by Schweke et al. predicts that homo-oligomers constitute approximately 45% of archaeal and bacterial proteomes and 20% of yeast and human proteomes [40]. This is consistent with our earlier theoretical prediction that homo-oligomerization is widespread due to the statistically enhanced self-attraction of protein interfaces [41–43].

Alongside oligomerization, intrinsically disordered regions (IDRs) modulate the specificity of nonconsensus TF-DNA recognition. In many cases, the contribution of IDRs can rival or even outweigh that of the structured DNA-binding domains (DBDs) [17,22–24,36,44–48]. Computational and molecular dynamics studies by Vuzman et al. have shown that charged IDRs act as flexible electrostatic antennas that maintain non-specific interactions with the DNA phosphate backbone and enable rapid inter-segment transfer via a “monkey-bar” mechanism [49–51]. These interactions also facilitate one-dimensional sliding along DNA, which depends on the charge distribution of the IDR and accelerates the TF search for target sites [52]. Recent work by Vidavski et al. suggests that IDRs direct TF binding to STRs; however, the structural mechanism of this effect remains an open question [36].

To investigate the combined effects of homo-oligomerization and IDRs on the chromatin conformational landscape, we selected Smad1 and Smad4 as our case study. Smad1 and Smad4 are key transcriptional regulators in embryonic stem cells (ESCs) [15,34,53–65]. Both TFs are relatively large (465 and 552 amino acids long, respectively) and contain a long intrinsically disordered linker region between the DNA-binding MH1 domain and the regulatory MH2 domain [47,59,60]. When these proteins oligomerize, they form large, dynamic assemblies of globular domains connected by flexible linkers. Such complexes are difficult to resolve with experimental methods, such as X-ray crystallography, NMR spectroscopy, and cryo-EM [66–70]. As a result, no full-length structures of Smad1 or Smad4 are available in the Protein Data Bank (PDB). Existing structures resolve either the MH1 or the MH2 domain in isolation [47,59,60], leaving the architecture of full-length Smad assemblies uncharacterized.

In this study, we overcome these experimental limitations by executing high-throughput AlphaFold 3 (AF3) simulations of full-length Smad1 and Smad4 bound to thousands of human genomic DNA sequences. We demonstrate that while both TFs assemble into an oligomeric architecture that strongly bends the DNA, they behave differently upon DNA-mediated tetramerization. Only the Smad1 tetramer exists in two distinct conformations, with and without 3D domain swapping [71] of the N-terminal *α*1-helices (hereafter, MH1-MH1 domain swapping). Our AF3 simulations predict that the intrinsically disordered linker region mediates the switch between these two conformations.

Combining these structural predictions with statistical-mechanics and pair-correlation analyses of micrococcal nuclease ChIP-seq (MNChIP-seq) data [10], we show that the GC-content-dependent domain-swapping propensity of Smad1 parallels two distinct *in vivo* binding modes governed by local GC-content, *k*-mers, and repetitive sequence symmetries. Furthermore, we establish the crucial regulatory role of the intrinsically disordered linker region in mediating the switch between these distinct topological states.

## Materials and methods

### Selection of genomic sequences

To compose an input dataset for AF3 simulations, we defined two groups of DNA sequences based on Smad1 MNChIP-seq data [10], mapped to the hg19 human genome assembly. The GC-rich group consisted of 1,746 promoter regions (transcription start site (TSS) ± 75 bp) with GC-content > 0.4 that overlap Smad1 peaks in differentiated endoderm (dEN; Gene Expression Omnibus (GEO) accession GSM1505734). The GC-poor group consisted of 1,000 regions with GC-content < 0.4 centered on Smad1 peaks in ESCs (GSM1505745). Together, these two groups comprise 2,746 sequences.

For statistical analysis of DNA sequence features (*k*-mers and repeat symmetries) at Smad1 binding regions, we compiled two groups of Smad1 MNChIP-seq binding peaks: a group of 5,330 GC-poor peaks in ESCs with GC-content below 0.4, and a group of 26,696 GC-rich peaks in dEN with GC-content above 0.6.

### AlphaFold 3 simulations

We ran AF3 with default parameters and one seed per input. Each simulation input consisted of four protein subunits, four Zn^2+^ ions, and one 150-bp-long double-stranded DNA. AF3 generated 5 structure predictions per simulation. We discarded predictions that AF3 flagged as having steric clashes.

### MH1-MH1 domain swap identification

To detect MH1-MH1 domain swaps, we applied a simplified version of the domain partitioning algorithm described in ref. [72]. The algorithm partitions the residues of two MH1 domains into two noncontiguous subsets, each of length *N*. Each subset combines the first *i* residues of one monomer with the remaining *N* − *i* residues of the other.

For each *i* from 0 to *N*, we calculated the number of inter-subset contacts. We defined two residues as being in contact if any pair of their heavy atoms was separated by no more than 5 Å. We counted each residue pair satisfying this criterion as one contact. If, for any *i* from 5 to *N* − 5, the number of inter-subset contacts was lower than for the contiguous case of *i* = 0, we classified the domains as swapped.

We applied the algorithm to each pair of protein subunits within a given structure. A structure was labeled as domain-swapped if at least one pair of subunits satisfied this criterion. We counted a DNA sequence as yielding domain swaps if at least one of its structure predictions contained a swap.

Visual inspection revealed that the algorithm produced false positives from structures with clashes between MH1 domains. To exclude such structures from further analyses, we discarded all predictions in which any pair of heavy atoms from two different MH1 domains was separated by no more than 1.1 Å. The number of discarded structures is outlined in Table S1.

### Radius of Gyration Calculation

To quantitatively characterize the compactness of predicted homotetrameric complexes, we employed the standard IUPAC radius of gyration formula [73]. For a set of atoms of mass *m_i_*, each located at a distance *r_i_* from the center of mass, the radius of gyration, *s*, is defined as the square root of the mass-average of *r_i_*^2^:

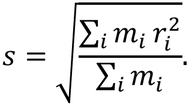

### k-mer free energy calculation

To evaluate k-mer specificity, we applied our previously established peak-over-background statistical energy model [34]. We randomly partitioned each group of MNChIP-seq binding peaks (GC-poor peaks in ESCs and GC-rich peaks in dEN) into an 80% training subset and a 20% testing subset. Using the training subset, the effective binding energy *U_k_*(*s*) (in units of *k_B_T*, where *k_B_* is the Boltzmann constant and *T* is temperature) for a given *k*-mer *s* was determined from its relative enrichment in peaks versus control background sequences:

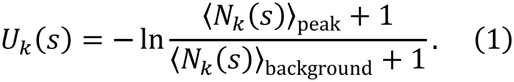

Here, ⟨*N_k_*(*s*)⟩_peak_ denotes the mean number of occurrences of the *k*-mer *s* (and its reverse complement) within the central 100-bp regions of MNChIP-seq binding peaks, while ⟨*N_k_*(*s*)⟩_background_ denotes the corresponding mean across non-overlapping 100-bp control regions located 100-bp upstream and downstream of the peak edges. We added a pseudocount of 1 to the numerator and denominator to regularize zero counts.

To assess how well these precomputed *k*-mer energies discriminate between bound and unbound DNA, we calculated the total statistical free energy *F_k_* (in units of *k_B_T*) for each sequence of length *L* = 100 bp in the remaining 20% testing subset:

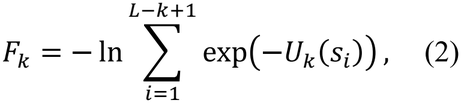

where *s_i_* denotes the *k*-mer spanning nucleotide positions *i* to *i* + *k* − 1. Lower values of *F_k_* correspond to a higher predicted probability of Smad1 binding. At *k* = 1, binding energies are assigned to individual nucleotides, so that *F*_1_ depends only on local GC-content, whereas *k* > 1 incorporates higher-order sequence specificity.

We quantified the predictive performance of *F_k_* across *k*-mer lengths (*k* = 1 to 12) using Receiver Operating Characteristic (ROC) curves. By varying the free energy classification threshold *F_t_*, we computed the true positive rate (TPR; fraction of peak sequences with *F_k_* < *F_t_*) against the false positive rate (FPR; fraction of background sequences with *F_k_* < *F_t_*). The resulting area under the ROC curve (AUC) represents the probability that a randomly selected Smad1 peak sequence has a lower free energy than a randomly selected control sequence.

Finally, the difference between the highest AUC and the AUC at *k* = 1 (ΔAUC) provides a single measure of GC-content-normalized k-mer specificity:

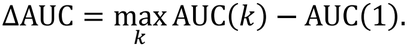

### Characterization of sequence repeat symmetries

To characterize the specificity of Smad1-binding genomic DNA sequences, we computed pair correlation functions similarly to our previous work [29,30,34]. For each sequence and each nucleotide type *α* ∈ {A, C, G, T}, the correlation function *η_αα_*(*x*) quantifies the excess probability of finding two identical nucleotides separated by a relative distance *x* compared to random permutations of the same sequence:

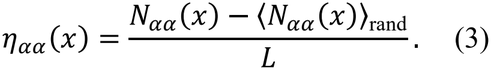

Here, *N_αα_*(*x*) is the observed number of nucleotide pairs of type *α* separated by distance *x* in a given sequence of length *L*, and ⟨*N_αα_*(*x*)⟩_rand_ is the expected number of such pairs in a randomly permuted sequence of the same nucleotide composition. Subtracting ⟨*N_αα_*(*x*)⟩_rand_ and dividing by *L* normalizes for differences in local nucleotide composition. We then averaged *η_αα_*(*x*) over all sequences in each group to compare repetitive sequence organization between GC-poor and GC-rich genomic regions.

Rather than estimating ⟨*N_αα_*(*x*)⟩_rand_ numerically by repeatedly reshuffling each sequence as in our previous work [34], we computed the exact expectation value:

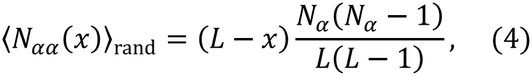

where *N_α_* is the total count of nucleotide *α* in the sequence, (*L* − *x*) is the number of available pair positions separated by distance *x*, and 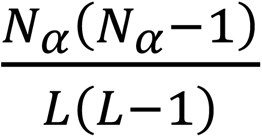 is the probability of an *α*-*α* pair occupying a given position.

### Composition of chimeric and mutant protein sequences

We formed the linker-swapped Smad1_4 chimera by replacing the Smad1 linker (residues 131-270) with the Smad4 linker (residues 137-322).

We formed the linker-swapped Smad4_1 chimera by replacing the Smad4 linker between the MH1 and MH2 domains (residues 137-322) with the Smad1 linker (residues 131-270).

We formed the loop1-swapped Smad4_1 chimera by replacing Smad4 loop1 (the loop between the first two α-helices of the MH1 domain, residues 27-32) with Smad1 loop1 (residues 21-24).

We formed the N-IDR+α1+loop1-swapped Smad4_1 chimera by replacing the N-terminal IDR (N-IDR), α1 helix, and loop1 of Smad4 (residues 1-32) with those of Smad1 (residues 1-24).

In the Smad4 p.Thr453_Ala486del mutant, we deleted residues Thr453–Ala486 of the MH2 domain.

### Structure visualization

We generated structural figures using PyMOL (The PyMOL Molecular Graphics System, Version 3.1.6.1 Schrödinger, LLC; Figs. 1A–D, 5A, 8C) and UCSF ChimeraX [74] (Fig. S3).

**Fig. 1.**
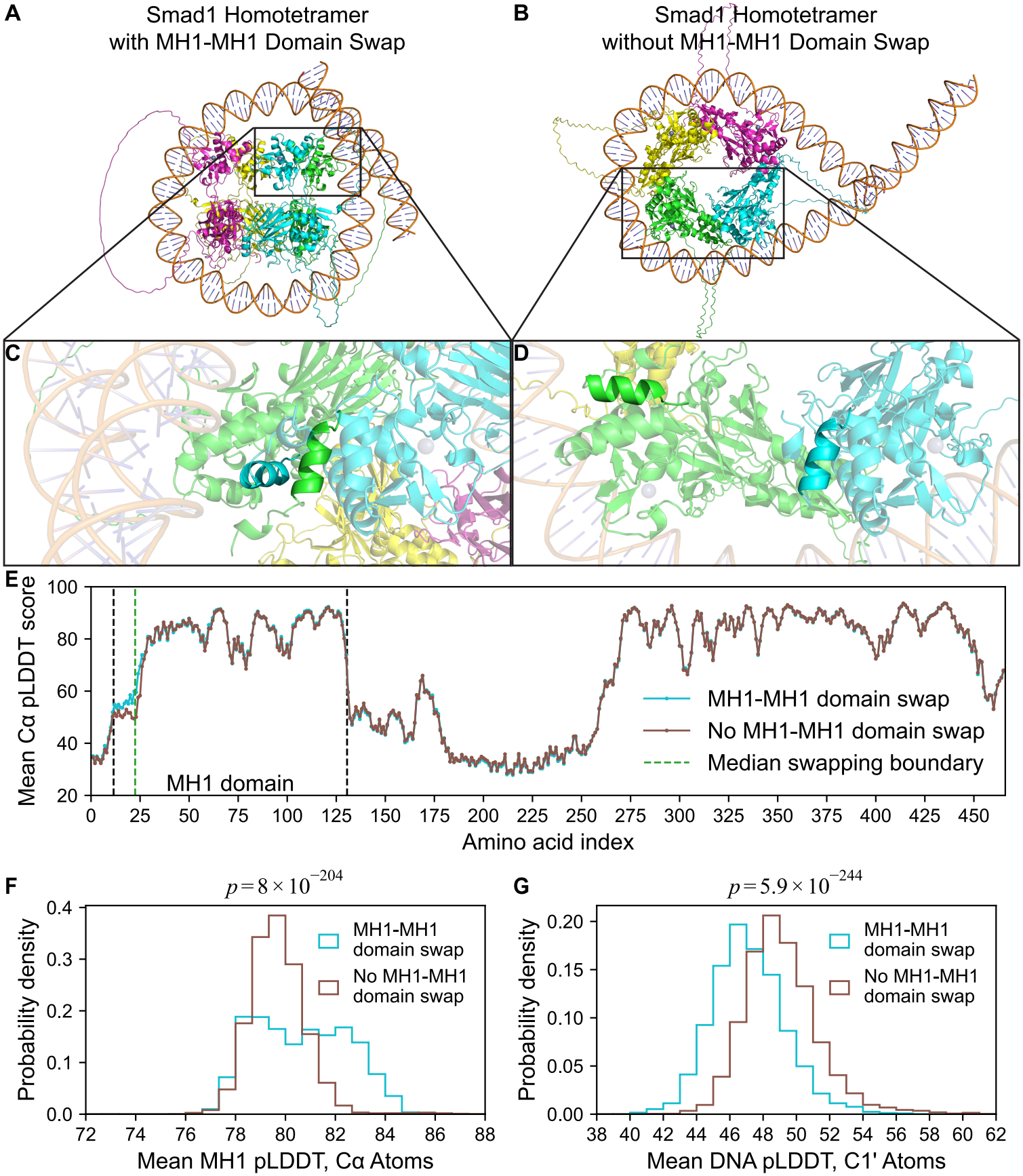
Smad1 homotetramer can form MH1-MH1 domain swaps upon DNA binding. (**A** and **B**) Examples of AF3 structure predictions of the Smad1 homotetramer bound to DNA. Smad1 subunits are colored green, cyan, magenta, and yellow. (**A**) An example with the MH1-MH1 domain swap. (**B**) An example without the MH1-MH1 domain swap. (**C** and **D**) Detailed view of the MH1 domains of the green and the cyan Smad1 subunits from **A** and **B**, respectively. The orientations in **C** and **D** are selected to match the MH1 domain position of the cyan Smad1 subunit. (**C**) An example with the MH1-MH1 domain swap; the domain-swapped segments are highlighted. (**D**) An example without the MH1-MH1 domain swap; the same segments that are swapped in **C** are highlighted. (**E**) Alpha-carbon pLDDT score profiles of Smad1 amino acid residues, averaged over 2,474 structure predictions with MH1-MH1 domain swaps (cyan) and 10,388 predictions without swaps (brown). The dashed black lines delineate the MH1 domain residues (Pro12-Val130), and the dashed green line highlights the median position of the swapping boundary between Gln22 and Gly23. (**F**) Probability distributions for the average pLDDT score of alpha-carbons within the MH1 domains of all four Smad1 subunits, plotted separately for the structure predictions with MH1-MH1 domain swap (cyan) and without MH1-MH1 domain swap (brown). (**G**) Probability distributions for the average pLDDT score of 1′-carbons of both DNA strands, plotted separately for the same two groups as in **F**. P-values in **F** and **G** were computed using the two-sample Kolmogorov-Smirnov test to compare structure predictions with and without MH1-MH1 domain swaps.

## Results

Smad1 forms MH1-MH1 domain swaps when bound to DNA as a homotetramer To characterize the DNA-bound Smad1 homotetramer, we executed AF3 simulations of full-length Smad1 bound to 2,746 human genomic DNA sequences, divided into GC-rich and GC-poor groups (see Methods). The majority of these structure predictions converged on an oligomeric architecture that strongly bends the DNA (Fig. 1A, B).

In this architecture, the regulatory MH2 domains formed a stable, invariant core. The subunits assembled into a ring-like structure driven by cyclic MH2-MH2 contacts, in which the C-terminal tail of one subunit interacts with the L3 loop of an adjacent subunit. This canonical oligomerization mechanism was previously described in ref. [65].

In contrast to the invariant MH2 ring, the DNA-binding MH1 domains adopted two distinct conformations. The first conformation is characterized by MH1-MH1 domain swapping, in which the N-terminal α1 helix of one Smad1 subunit contacts the α2, α3, and α4 helices of an adjacent subunit (Fig. 1A, C). This conformation aligns with previous crystal structures of truncated MH1 domains of Smad1 [53] and of the other bone morphogenetic protein (BMP)-regulated Smad family members, Smad5 and Smad9 [75]. In the second conformation, the α1 helix instead packs against the α2, α3, and α4 helices of its own subunit, yielding few MH1-MH1 contacts (Fig. 1B, D).

To identify MH1-MH1 domain swaps in the AF3 structure predictions for all 2,746 DNA sequences, we applied a simplified version of the domain partitioning algorithm described in ref. [72] (see Methods). Of the 12,862 structure predictions that remained after removing structures with steric clashes, 2,474 (19%) contained a domain swap, and 10,388 (81%) did not. Overall, 36.6% of the tested DNA sequences yielded at least one structure prediction with an MH1-MH1 domain swap.

Based on the presence of domain swaps, we divided the predicted structures into two groups and compared their predicted local distance difference test (pLDDT) scores, the per-atom confidence measure of AF3. Structures with MH1-MH1 domain swaps exhibited higher average pLDDT scores in the MH1 domains than structures without swaps (Fig. 1E, F). The largest difference in pLDDT scores was at the α1 helix, the region that participates in domain swapping (Fig. 1E). The average pLDDT scores at the α1 helix were lower than at the other ordered segments of the MH1 domain (Fig. 1E). In contrast to the MH1 domains, the average pLDDT scores for DNA atoms were higher in structures without swaps (Fig. 1G). Consistent with this, domain-swapped MH1 domains formed fewer contacts with DNA (Fig. S1A) and the domain-swapped Smad1 homotetramer was more compact, with a smaller average radius of gyration (Fig. S2A).

Next, we examined how GC-content affects MH1-MH1 domain swapping in the DNA-bound Smad1 homotetramer. We observed that a higher fraction of GC-poor sequences (45.2%) than of GC-rich sequences (31.6%) yielded at least one structure prediction with an MH1-MH1 domain swap (Fig. 2A). In addition, the effect of domain swapping on pLDDT scores (higher pLDDT in the MH1 domain and lower pLDDT in DNA) was more pronounced for GC-poor DNA sequences (Fig. 2B, C).

**Fig. 2.**
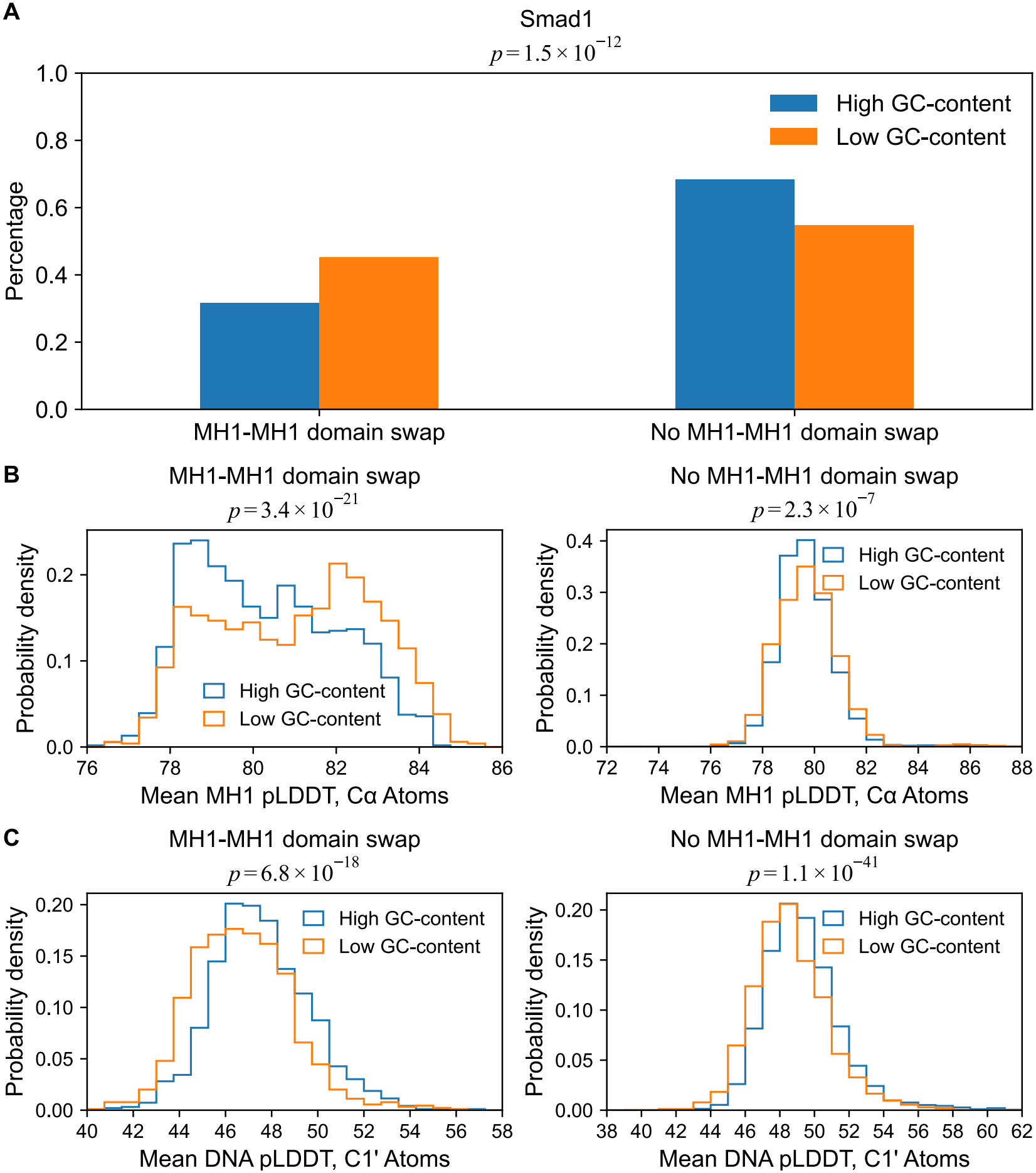
GC-poor DNA sequences show a higher propensity for Smad1 MH1-MH1 domain swapping than GC-rich sequences. (**A**) Percentage of the tested DNA sequences with at least one predicted MH1-MH1 domain swap in the Smad1 homotetramer versus percentage of the sequences with zero predicted swaps. The percentage was calculated separately for the GC-rich (blue) and GC-poor (orange) sequences. The p-value was calculated using Pearson’s chi-squared test with Yates’ correction. (**B**) pLDDT score distributions for MH1 domain alpha-carbons in the predicted structures with the MH1-MH1 domain swap (left) and in the structures without the swap (right). (**C**) pLDDT score distributions for 1′-carbons of both DNA strands in the structures with the MH1-MH1 domain swap (left) and in the structures without the swap (right). The p-values in **B** and **C** were computed using the two-sample Kolmogorov-Smirnov (K-S) test to compare predictions with GC-rich and GC-poor DNA.

We performed additional AF3 simulations of the Smad1 homotetramer without DNA. None of the 25 structure predictions (5 seeds, 5 models per seed) contained an MH1-MH1 domain swap (Fig. S3). This suggests that MH1-MH1 domain swapping is not an intrinsic property of the Smad1 homotetramer and requires DNA binding.

### Distinct sequence features govern Smad1 binding in GC-poor and GC-rich genomic regions

Having established that MH1-MH1 domain swapping in the Smad1 homotetramer depends on DNA binding and is sensitive to GC-content, we next examined how consensus and nonconsensus DNA sequence features govern Smad1 binding in GC-poor and GC-rich genomic regions. We previously showed [34] that Smad1 has bimodal binding specificity: it predominantly occupies GC-poor genomic regions in undifferentiated ESCs but shifts toward GC-rich regions upon differentiation into dEN (Fig. S4). To identify what distinguishes these two binding modes, we analyzed Smad1 MNChIP-seq peaks in ESCs and dEN.

We first evaluated the prevalence and enrichment of established Smad1 consensus motifs in these two groups of peaks (Fig. 3A). Specifically, we calculated the fraction of Smad1 peaks containing at least one canonical `CAGAC` motif or the GC-rich `GGC(GC|CG)` motif and compared these fractions with those in nearest-neighbor control sequences matched for local GC-content. Both motifs were quantified separately in the GC-poor ESC group (GC-content < 0.4) and the GC-rich dEN group (GC-content > 0.6). In the GC-poor ESC group, the canonical `CAGAC` motif is significantly enriched in Smad1 peaks (39%) compared to the control sequences (34%) (Fig. 3A, left). In the GC-rich dEN group, `CAGAC` occurs at a higher overall frequency (62%) due to the higher GC-content, but its frequency in Smad1 peaks is indistinguishable from that in the control sequences, indicating no specific enrichment (Fig. 3A, left). In contrast, the `GGC(GC|CG)` motif is rare and not enriched relative to the control sequences in the GC-poor ESC group (5.1% versus 4.4%), whereas in the GC-rich dEN group it is both highly prevalent and significantly enriched in Smad1 peaks relative to the control sequences (94% versus 86%) (Fig. 3A, right).

**Fig. 3.**
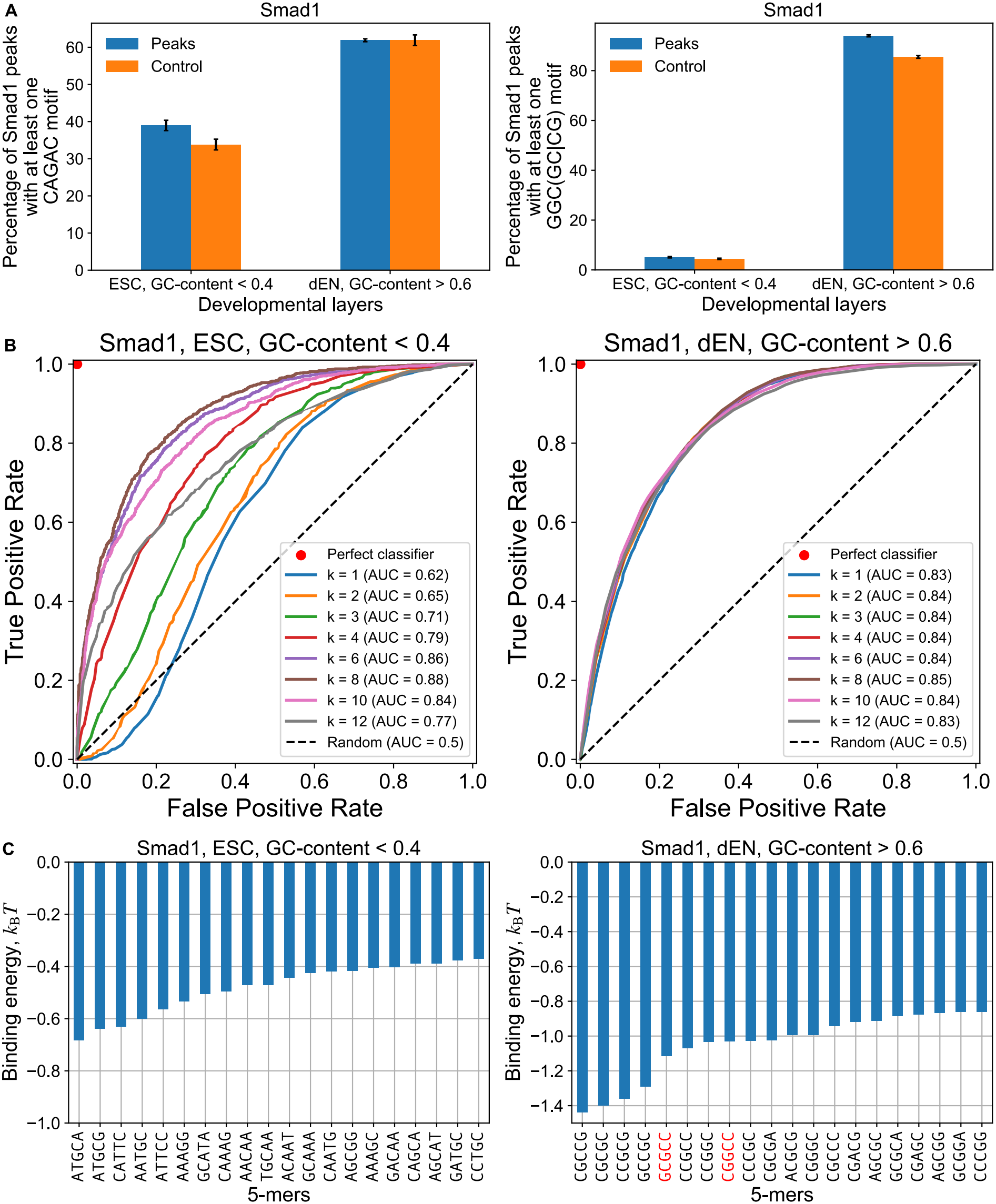
Smad1 binding in GC-poor genomic regions (in ESCs) relies on higher-order *k*-mer specificity, whereas binding in GC-rich regions (in dEN) is governed by local GC-content. (**A**) Fraction of MNChIP-seq peaks containing consensus Smad1 binding motifs in the GC-poor ESC and GC-rich dEN groups. The left plot displays the fraction of Smad1 MNChIP-seq peaks (blue) containing at least one `CAGAC` motif, while the right plot displays the fraction containing at least one `GGC(GC|CG)` motif. Both plots compare these peak fractions against a corresponding set of nearest-neighbor control sequences (orange). Each plot shows two groups: GC-poor peaks in embryonic stem cells (ESCs) with GC-content below 0.4, and GC-rich peaks in differentiated endoderm (dEN) with GC-content above 0.6. Motif counting was performed along the entire width of each peak. For the control, we selected non-overlapping genomic sequences located 100 bp upstream and 100 bp downstream from each peak, with lengths matching the width of the nearest peak. For each sequence group, we retained only control sequences that met the GC-content threshold of that group. The resulting dataset consists of 5,330 peaks and 7,217 control sequences for the GC-poor ESC group, and 26,696 peaks and 9,936 control sequences for the GC-rich dEN group. Error bars represent one standard deviation in each direction around the mean, calculated across five randomly split subgroups. (**B**) Receiver Operating Characteristic (ROC) curves evaluating the predictive performance of the previously described energy model across k-mer lengths. Curves show the classification of Smad1 binding peaks against background sequences separately for the GC-poor ESC group on the left and the GC-rich dEN group on the right. The prediction of whether a sequence belongs to a peak or background is based on its free energy defined by Eq. (2), using the energy model established in ref. [34]. Model binding energies were precomputed on a training set comprising 80% of the dataset, and performance was evaluated on a testing set consisting of the remaining 20%. The x-axis shows the false positive rate (FPR), and the y-axis shows the true positive rate (TPR). Pairs of TPR and FPR across classification thresholds form a ROC curve for each k-mer length; for readability, a representative subset of lengths (k = 1, 2, 3, 4, 6, 8, 10, and 12) is displayed. The diagonal dashed line indicates a random classifier (AUC = 0.5), and the red dot marks a perfect classifier at coordinates (0, 1). The area under the ROC curve (AUC) quantifies the probability that a randomly chosen peak sequence has a lower free energy than a randomly chosen background sequence. (**C**) The 5-mers with the lowest binding energies (in *k_B_T* units) within the previously established peak-over-background energy model for Smad1. According to the model [34], the binding energy of each k-mer is defined by Eq. (1). MNChIP-seq data were taken from ref. [10]; we used 80% of the peaks as a training subset to estimate the binding energies of k-mers. The `CAGAC` consensus binding motif (and its reverse complement) does not appear among the lowest-energy 5-mers in the GC-poor ESC group (left plot). In contrast, 5-mers matching the `GGC(GC|CG)` consensus motif (`GCGCC` and `CGGCC`, the reverse complements of `GGCGC` and `GGCCG`) are among the lowest-energy sequences in the GC-rich dEN group and are highlighted in red (right plot).

Motif counting, however, probes only predefined consensus sequences. To evaluate Smad1 sequence specificity across all possible short nucleotide sequences of length *k* (*k*-mers), we applied our previously established peak-over-background statistical energy model [34] (see Materials and Methods) separately to the GC-poor ESC and GC-rich dEN groups.

Comparing k-mer specificity between the two groups reveals two distinct modes of Smad1-DNA recognition (Fig. 3B). In the GC-poor ESC group (Fig. 3B, left), local GC-content alone (*k* = 1) provides modest predictive power (AUC = 0.62), but performance increases with *k*-mer length, reaching a maximum at *k* = 8 (AUC = 0.88). This gain (ΔAUC = 0.26) shows that Smad1 binding in GC-poor genomic regions relies on higher-order k-mer specificity. Among the 20 lowest-energy 5-mers in the GC-poor ESC group (Fig. 3C, left), neither the canonical `CAGAC` motif nor its reverse complement (`GTCTG`) appears. Instead, the lowest-energy 5-mers in ESCs are dominated by sequences containing `ATGC`/`TGCAA` cores (such as `ATGCA`, `ATGCG`, `AATGC`, and `TGCAA`) and by `ACAAT`, `CAATG`, and `AACAA`. These 5-mers overlap the binding motifs of the core pluripotency TFs Oct4 (ATGCAAAT) and Sox2 (`CATTGTT`/`AACAATG`), which co-occupy ESC enhancers with Smad1 [15]. In contrast, in the GC-rich dEN group (Fig. 3B, right), local GC-content alone (*k* = 1) already provides high predictive power (AUC = 0.83), and extending the *k*-mer length yields only a small improvement, reaching at most AUC = 0.85 at *k* = 8. Consistent with this, all 20 lowest-energy 5-mers in the GC-rich dEN group (Fig. 3C, right) have GC-content of 0.8 or 1.0 and contain at least one CpG dinucleotide. Moreover, several CpG-rich 5-mers (`CGCCG`, `CGCGC`, `CCGCG`, and `GCCGC`) rank above the 5-mers matching the `GGC(GC|CG)` motif (`GCGCC` and `CGGCC`, highlighted in red). Thus, Smad1 binding in GC-rich dEN genomic regions is governed mainly by local GC-content rather than by specific higher-order k-mers.

Beyond individual *k*-mers, nonconsensus TF-DNA recognition is also influenced by repetitive DNA sequence elements [28–36]. To test whether the GC-poor ESC and GC-rich dEN groups of Smad1 peaks also differ in their repeat symmetries, we computed the normalized pair correlation functions *η_αα_*(*x*) [29,30,34] (see Materials and Methods) for the central *L* = 100 bp regions of the Smad1 MNChIP-seq peaks (Fig. 4).

**Fig. 4.**
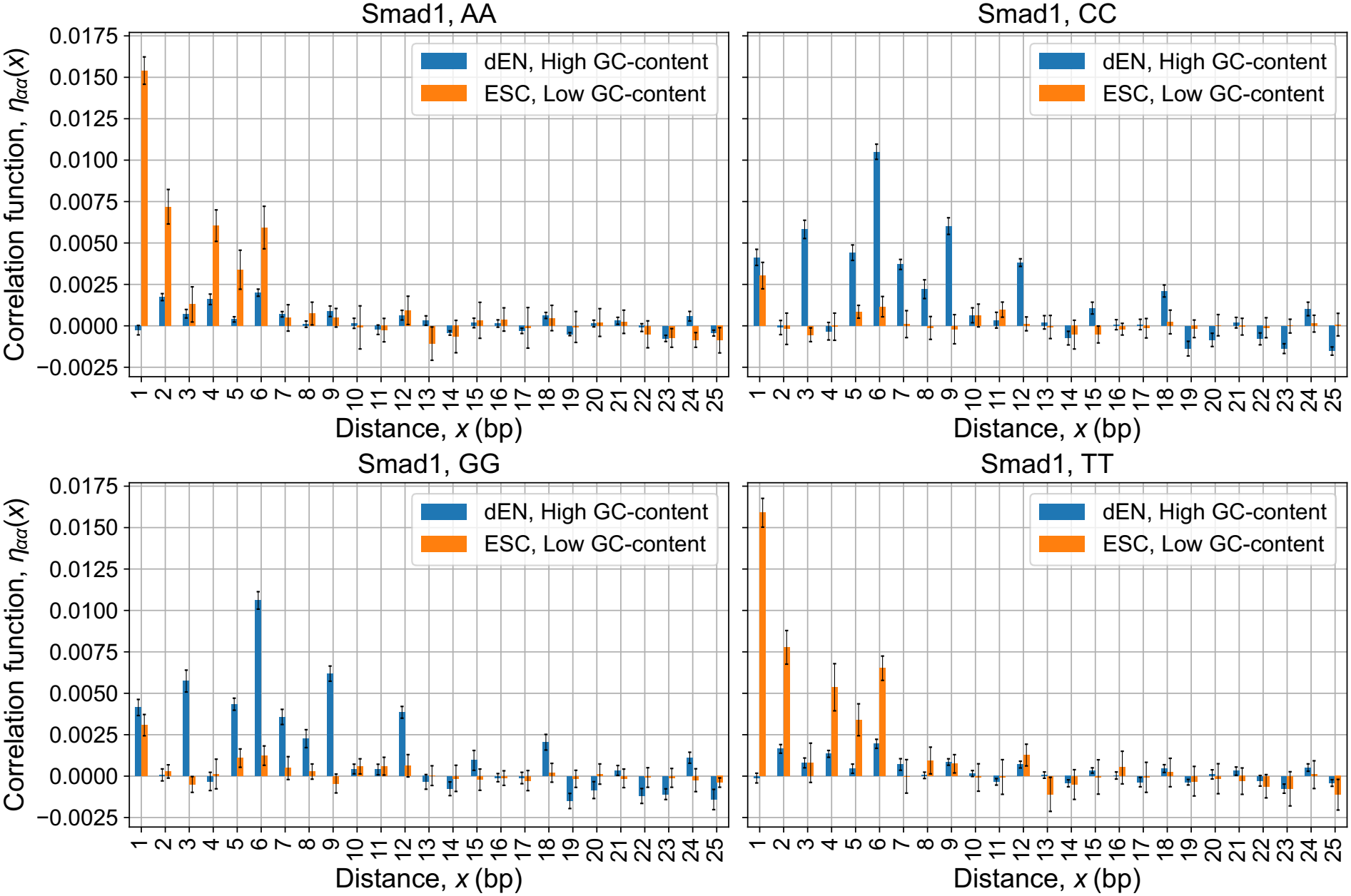
GC-poor and GC-rich genomic regions bound by Smad1 exhibit distinct repetitive DNA sequence symmetries. Correlation functions were computed according to Eq. (3) for the two groups of genomic DNA sequences as a function of the relative distance x between the pair of nucleotides of a given type (A, C, G, or T). The GC-rich group contains the central 100-bp regions of Smad1 MNChIP-seq peaks in dEN with GC-content above 0.6, and the GC-poor group contains the central 100-bp regions of Smad1 MNChIP-seq peaks in undifferentiated ESCs with GC-content below 0.4. To compute error bars for each group, we divided the group into ten subgroups with an equal number of sequences and computed the mean correlation functions, *η*_αα_ (*x*), for each subgroup. We then computed the standard deviation of the mean correlation functions between subgroups. Error bars represent one standard deviation in each direction around the mean (i.e., two standard deviations overall).

The correlation profiles show that Smad1 peaks in ESCs and dEN have distinct repetitive sequence signatures (Fig. 4). In the GC-poor ESC group (GC-content < 0.4), the correlation functions *η*_AA_(*x*) and *η*_TT_(*x*) are elevated at short relative distances, with a sharp peak at *x* = 1 (Fig. 4, top-left and bottom-right). This peak reflects an enrichment of homopolymeric poly(A) and poly(T) tracts. In contrast, in the GC-rich dEN group (GC-content > 0.6), the cytosine and guanine correlation functions, *η*_CC_(*x*) and *η*_GG_(*x*), have a prominent peak at *x* = 6 (corresponding to the gapped repetitive patterns [`CNNNNNC`] and [`GNNNNNG`]), which distinguishes GC-rich from GC-poor Smad1 binding regions (Fig. 4, top-right and bottom-left). These correlation profiles closely resemble the repeat-symmetry patterns that we previously identified for other pluripotency TFs, such as Nanog and Otx2 [34], suggesting that these GC-content-dependent repeat symmetries are a general feature of pluripotency TF binding regions across developmental stages. Thus, the two Smad1 binding modes differ both in their repeat symmetries and in their propensity for MH1-MH1 domain swapping: GC-poor regions, enriched in poly(A)/poly(T) tracts, show a higher swapping propensity than GC-rich regions, enriched in gapped [CNNNNNC]/[GNNNNNG] patterns (Figs. 2A and 4).

### The Smad4 homotetramer does not form MH1-MH1 domain swaps when bound to DNA

To determine whether DNA-mediated MH1-MH1 domain swapping is unique to Smad1 or shared by other Smad family members, we performed AF3 simulations of the Smad4 homotetramer bound to the same 2,746 genomic DNA sequences. Like Smad1, Smad4 consists of two domains, MH1 and MH2, connected by an intrinsically disordered linker. According to pairwise alignment with EMBOSS Needle [76], the MH1 domains of Smad1 and Smad4 share 51.6% sequence identity, the MH2 domains 39.2%, and the linkers only 16.4%. The MH1 domains have similar lengths (119 and 121 amino acids in Smad1 and Smad4, respectively), whereas the MH2 domain and the linker are longer in Smad4 (230 and 186 amino acids) than in Smad1 (195 and 140 amino acids).

Like the Smad1 homotetramer, the DNA-bound Smad4 homotetramer assembled into an oligomeric architecture that strongly bends the DNA (Fig. 5A), with similar locations of protein-DNA contacts (Fig. S1B) but a larger average radius of gyration (Fig. S2B). The pLDDT scores in the Smad4 MH1 domain showed little sensitivity to GC-content (Fig. 5B), whereas the pLDDT scores for DNA atoms were higher in structures bound to GC-rich DNA (Fig. 5C).

**Fig. 5.**
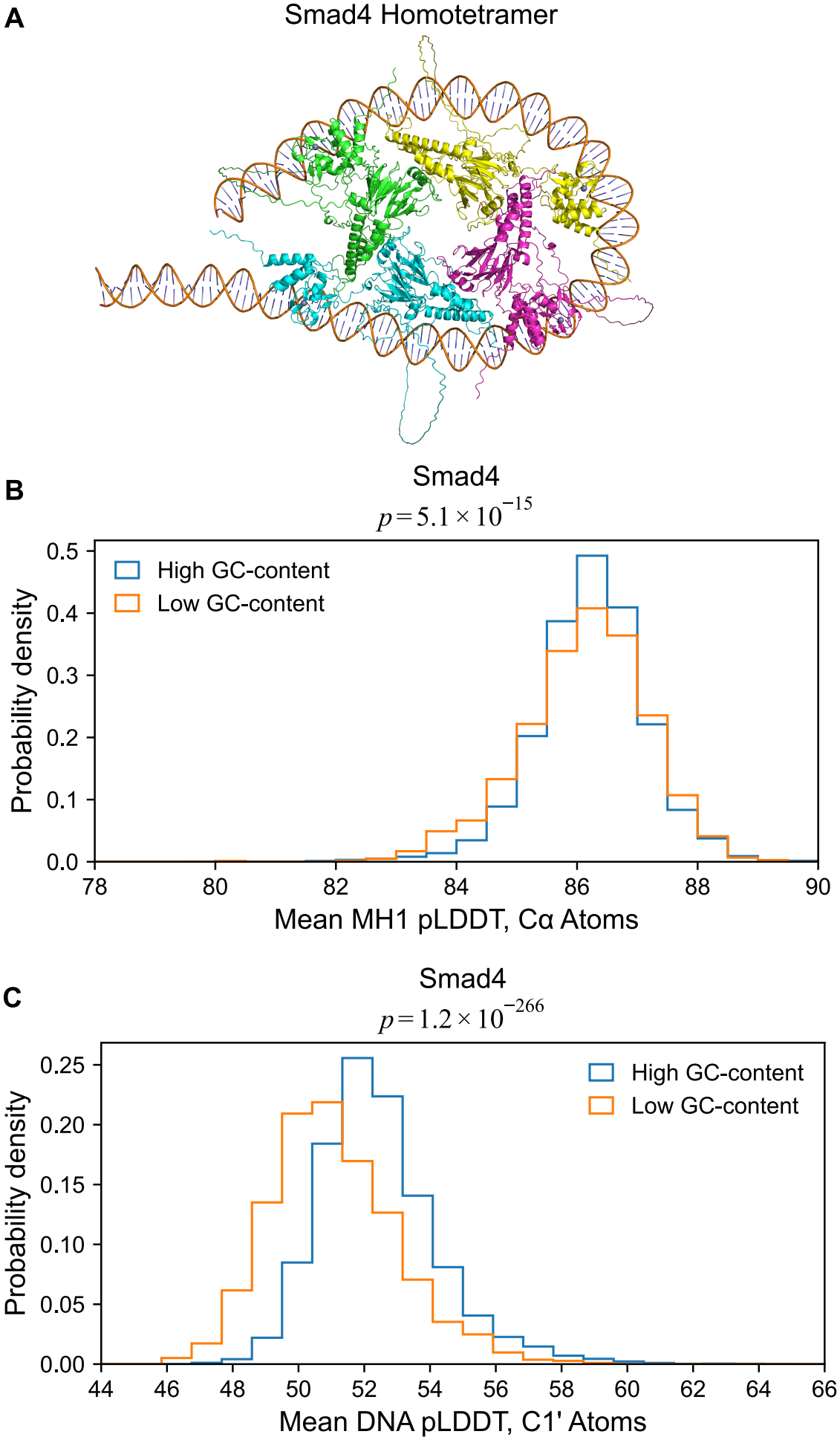
Predicted Smad4 homotetrameric complexes bound to GC-rich genomic sequences have higher pLDDT scores in DNA atoms than those bound to GC-poor genomic sequences. **(A) An example** of an AF3 structure prediction of the Smad4 homotetramer bound to DNA. **(B)** pLDDT score distributions for alpha-carbons within the Smad4 MH1 domain in the predicted structures of homotetrameric Smad4-DNA complexes. **(C)** pLDDT score distributions for 1′-carbons of both DNA strands in the same structures. The p-values in **B** and **C** were computed using the two-sample Kolmogorov-Smirnov (K-S) test to compare predictions with GC-rich and GC-poor DNA.

However, unlike Smad1, the Smad4 homotetramer did not form MH1-MH1 domain swaps in any of the predicted structures (Fig. 6A). Compared with Smad1 homotetramer structures without domain swaps, Smad4 homotetramer structures had higher pLDDT scores in both the MH1 domain and DNA (Fig. 6B, C). The difference in the MH1 domain can be attributed to the α1 helix, which has lower pLDDT scores than the rest of the MH1 domain in Smad1 but not in Smad4 (Fig. S5).

**Fig. 6.**
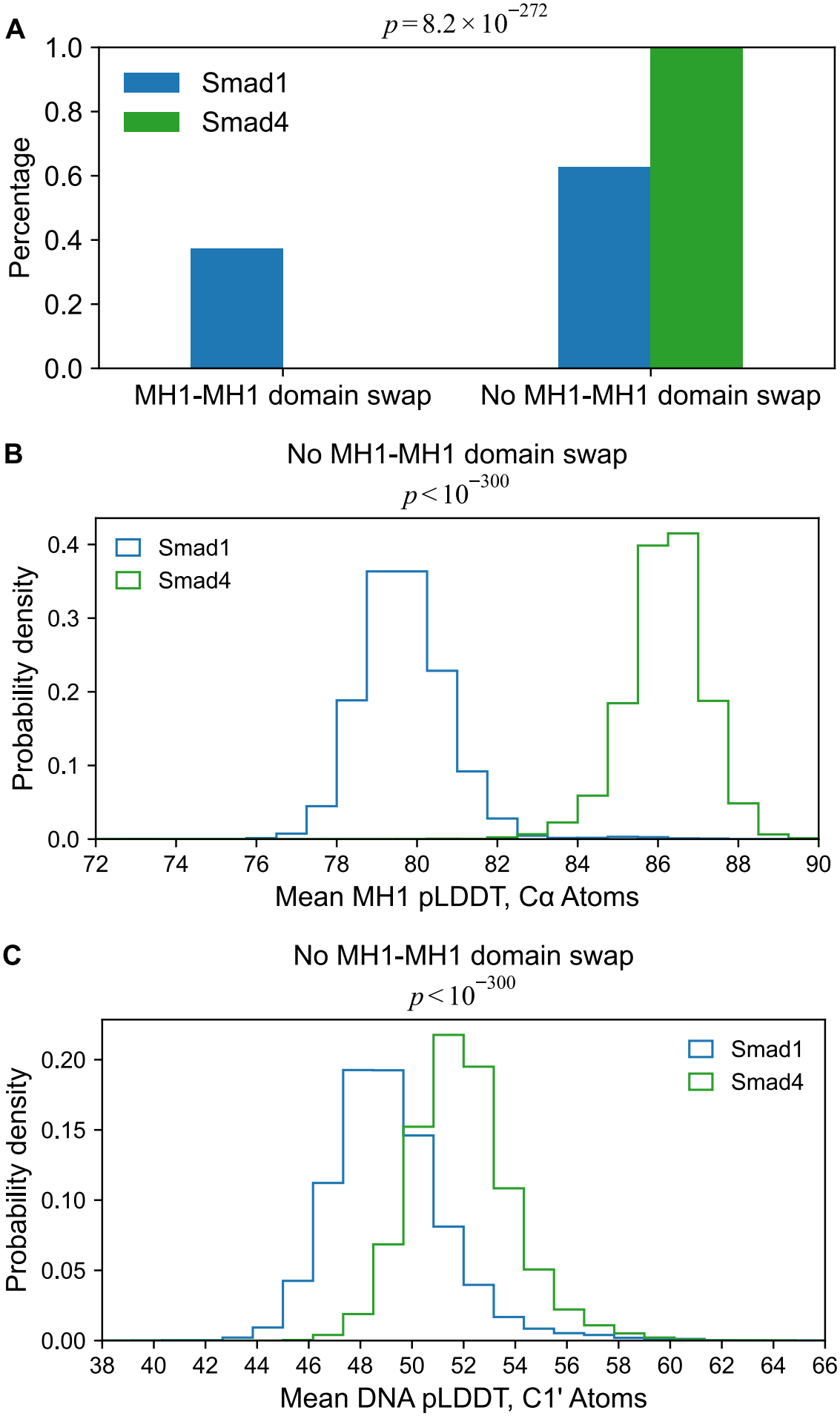
The Smad4 homotetramer does not form MH1-MH1 domain swaps when bound to DNA. **(A)** Percentage of the tested DNA sequences with at least one predicted MH1-MH1 domain swap in Smad1 (blue) and Smad4 (green) homotetramers versus percentage of the sequences with zero predicted swaps. The p-value was calculated using Pearson’s chi-squared test with Yates’ correction. **(B)** pLDDT score distributions for MH1 domain alpha-carbons in the predicted structures without the MH1-MH1 domain swap. (**C**) pLDDT score distributions for 1′-carbons of both DNA strands in the structures without the MH1-MH1 domain swap. The p-values in **B** and **C** were computed using the two-sample Kolmogorov-Smirnov (K-S) test to compare predictions with Smad1 and Smad4 homotetramers.

### Linker-MH2 interactions modulate the propensity for MH1-MH1 domain swapping

Smad1 and Smad4 share the same domain architecture, yet only Smad1 forms MH1-MH1 domain swaps. To determine which protein regions underlie this difference, we performed AF3 simulations of several chimeric protein sequences bound to genomic DNA sequences from the same set (Table S1). All chimeras preserved the two structural domains, MH1 and MH2, and the disordered linker between them (Figs. 7A and S6A). These simulations showed that the linker contributes to swap formation. The Smad1 chimera with the Smad4 linker (termed linker-swapped Smad1_4 chimera) produced structures with MH1-MH1 domain swaps for 18.8% of tested DNA sequences, down from 36.6% in wild-type Smad1 (Fig. 7C). This linker replacement also reduced the sensitivity of domain swapping to GC-content: we observed almost no difference in the percentage of GC-poor and GC-rich DNA sequences yielding MH1-MH1 domain swaps (Fig. S7). In contrast, the Smad4 chimera with the Smad1 linker (linker-swapped Smad4_1 chimera) formed no structures with domain swaps, as observed for wild-type Smad4. This suggests that the difference in domain-swapping propensity between Smad1 and Smad4 cannot be explained by the sequence variations in the linker alone (Fig. 7C).

**Fig. 7.**
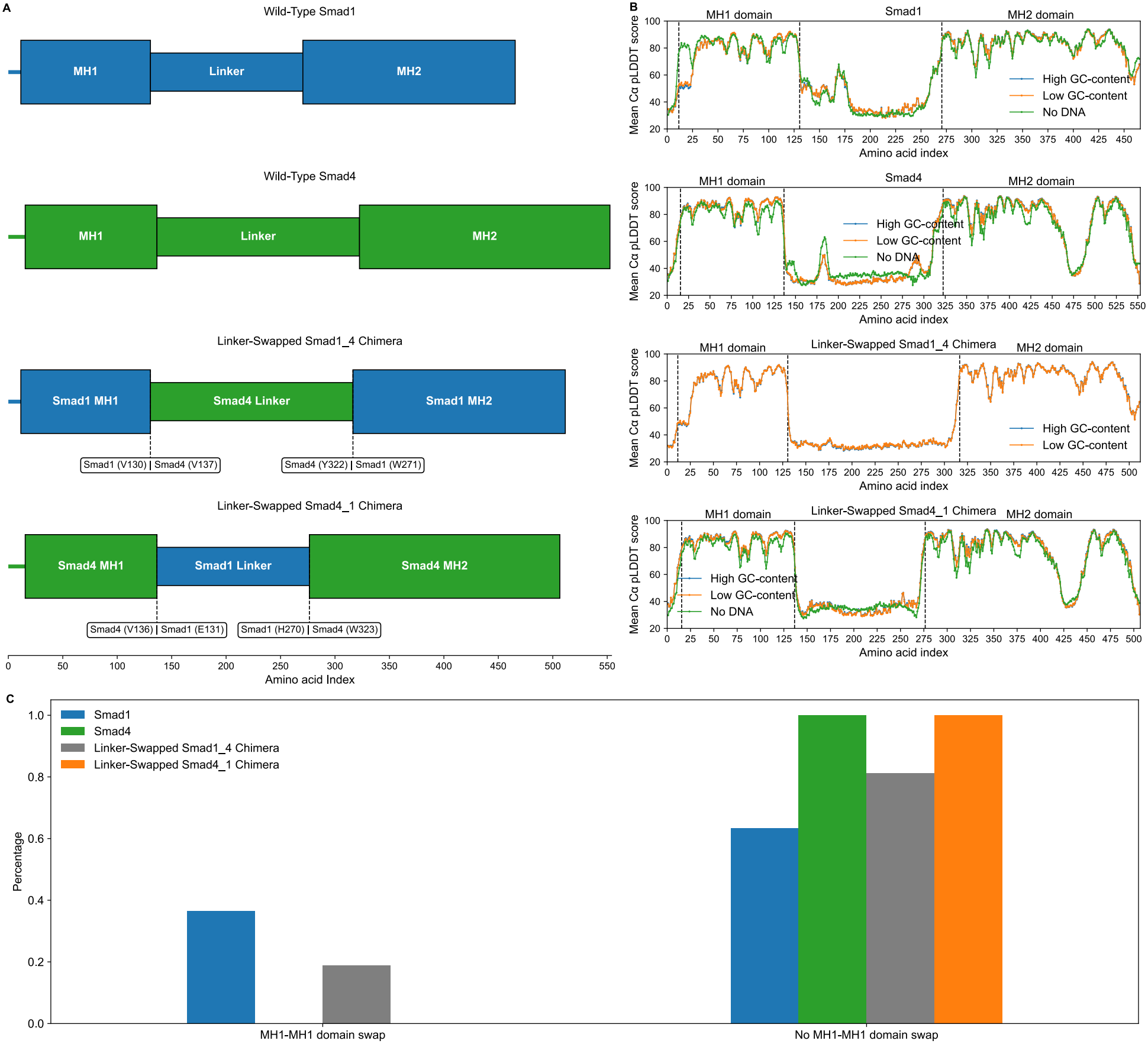
Linker replacement in Smad1 reduces its propensity to form MH1-MH1 domain swaps; linker replacement in Smad4 is insufficient to induce MH1-MH1 domain swaps. **(A)** Schematic representation of the linker-swapped Smad1_4 and the linker-swapped Smad4_1 chimeric sequences, composed of wild-type Smad1 and Smad4. Segments taken from wild-type Smad1 and Smad4 are shown in blue and green, respectively. The dashed lines mark the splice sites, and the adjacent text boxes indicate the boundary amino acid residues in the wild-type Smad1/4 numbering. **(B)** Alpha-carbon pLDDT score profiles of amino acid residues, averaged over structure predictions with GC-rich DNA (blue), GC-poor DNA (orange), and predictions without DNA (green). The first two dashed lines delineate the MH1 domain residues, and the third line marks the start of the MH2 domain. **(C)** Percentage of the tested DNA sequences with at least one predicted MH1-MH1 domain swap in wild-type Smad1, wild-type Smad4, and the chimeras versus percentage of the sequences with zero predicted swaps.

The pLDDT score profiles showed local peaks in the linker region of wild-type Smad1 (residues 168–172), wild-type Smad4 (residues 180–184), and most chimeras, except the linker-swapped chimeras (Figs. 7B and S6B). These peaks are associated with intra- and intermolecular linker-MH2 contacts (Fig. 8A, B). The wild-type Smad1 and Smad4 linkers formed parallel β-sheets with the MH2 domains, whereas the linker of the linker-swapped Smad1_4 chimera formed antiparallel β-sheets (Fig. 8C). The linker-swapped Smad4_1 chimera lost the linker-MH2 interface entirely (Fig. 8C).

**Fig. 8.**
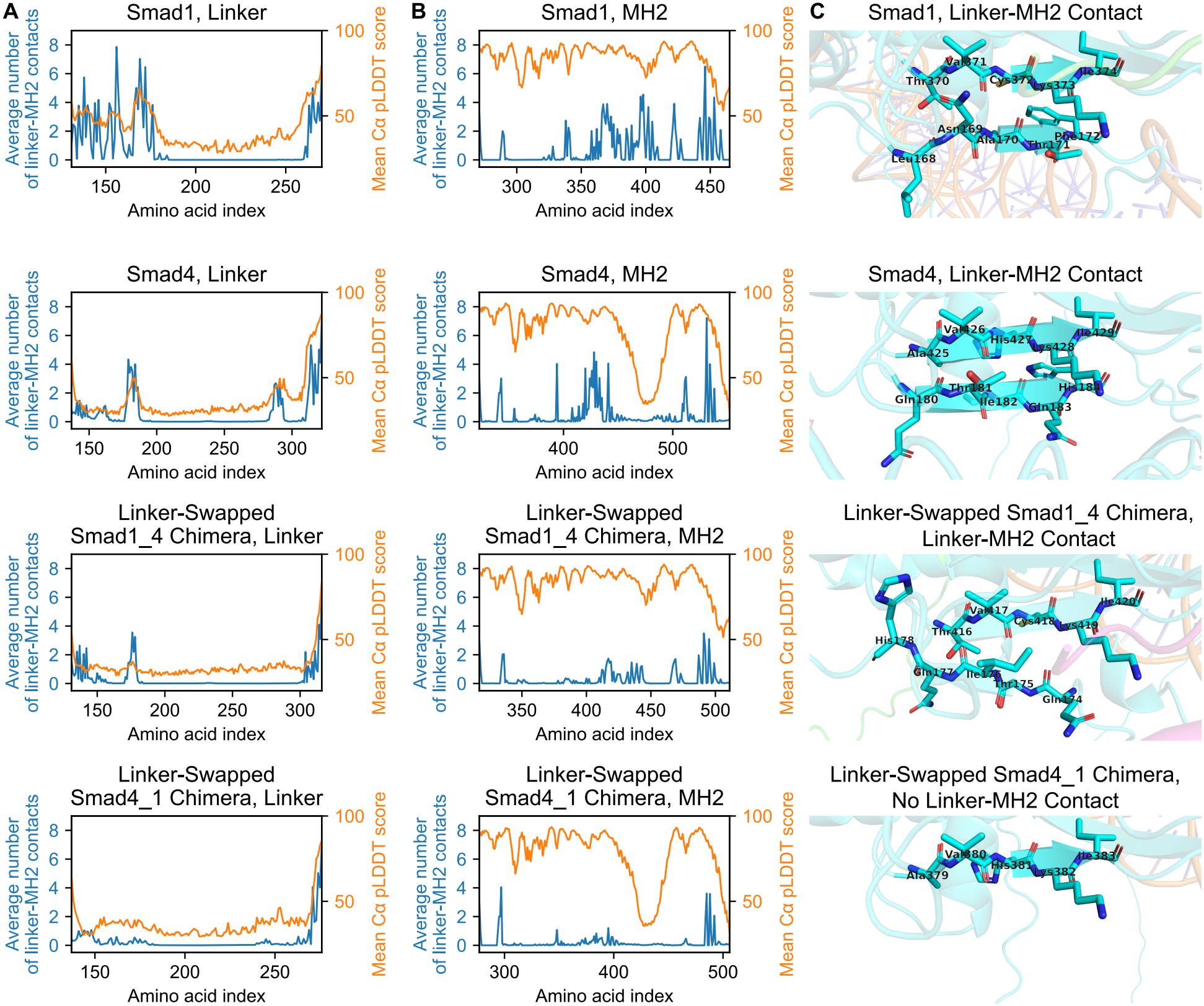
Higher pLDDT scores in the linker are associated with linker-MH2 contacts; linker exchange reduces the number of linker-MH2 contacts in both Smad1 and Smad4. **(A)** Average number of intra- and intermolecular linker-MH2 contacts per amino acid residue of the linker (blue line), plotted together with the average pLDDT score of the corresponding alpha-carbon (orange line). **(B)** Same as **A**, but with the number of linker-MH2 contacts calculated per amino acid residue of the MH2 domain. **(C)** Examples of linker-MH2 contacts, which are present in the structure predictions with wild-type Smad1, wild-type Smad4, and linker-swapped Smad1_4 chimera, and are absent in the structure predictions with the linker-swapped Smad4_1 chimera. In all the examples, the MH2 domain β-strand is located on top and directed from left to right.

In addition to forming antiparallel *β*-sheets, the linker-swapped Smad1_4 chimera reversed the relationship between GC-content sensitivity and linker-MH2 interactions observed in wild-type Smad1. Whereas replacing the Smad1 linker nearly abolished the GC-content sensitivity of MH1-MH1 domain swapping (Fig. S7), it introduced a GC-content sensitivity of the number of linker-MH2 contacts that is absent in both wild-type proteins (Figs. S8 and S9). Smad1_4 structures bound to GC-poor DNA had, on average, more linker-MH2 contacts than those bound to GC-rich DNA (Fig. S8). This difference arose from a higher fraction of structures bound to GC-rich DNA that lacked contacts at the linker segment containing the pLDDT peak (residues 174–178; Fig. S9).

Thus, GC-content modulates domain swapping without affecting linker-MH2 contact counts in wild-type Smad1, whereas it modulates linker-MH2 contact counts without affecting domain swapping in the Smad1_4 chimera. This decoupling suggests that the number of linker-MH2 contacts does not directly determine the domain-swapped state. Indeed, both the average number and the distribution of linker-MH2 contacts were nearly identical between structures with and without MH1-MH1 domain swaps in both wild-type Smad1 and the Smad1_4 chimera (Figs. S10 and S11).

To clarify how the linker influences domain swapping without altering linker-MH2 contact counts between the two states, we also examined linker-MH1 and MH1-MH2 contacts. Whereas the linkers and MH1 domains formed almost no contacts (Fig. S12), the MH1 and MH2 domains formed a substantial number of contacts, especially in structures without MH1-MH1 domain swaps (Fig. S13). Wild-type Smad1 formed, on average, fewer MH1-MH2 contacts than the linker-swapped Smad1_4 chimera, although both have the same MH1 and MH2 sequences (Fig. S13). These findings suggest that the linker regulates domain swapping indirectly: by forming linker-MH2 contacts and modulating MH1-MH2 contacts, it enables the coexistence of two structural populations, with and without domain swaps.

### Local modifications in MH1 and MH2 domains are insufficient for domain swapping

As we demonstrated in the previous section, although the Smad1 linker cannot induce MH1-MH1 domain swaps on its own, it regulates domain swapping indirectly, as evidenced by the changes in linker-MH2 and MH1-MH2 contact profiles. To test this indirect mechanism further, we investigated whether domain-swapped structures can arise from local modifications of the Smad4 MH1 or MH2 domains.

For that purpose, we tested two additional chimeric constructs, predominantly based on the Smad4 amino acid sequence (Fig. S6A). The first chimera, termed loop1-swapped Smad4_1 chimera, was formed by substituting the Smad4 loop1 between α1 and α2 helices (residues 27–32) with the Smad1 loop1 (residues 21–24). We replaced the loop1 segment because it marks the domain-swapping boundary in Smad1 (Fig. 1E, the dashed green line). The second chimera was formed by replacing the entire segment that participates in domain swapping in Smad1: loop1, α1 helix, and the N-terminal IDR (termed N-IDR+α1+loop1-swapped Smad4_1 chimera). Neither of these two chimeras yielded domain-swapped structures (Fig. S6C). This suggests that domain swapping cannot be explained by sequence properties of the MH1 domain alone.

In addition, we tested another construct, Smad4 p.Thr453_Ala486del, which lacks the alanine- and glutamine-rich segment in the Smad4 MH2 domain (residues 453–486). This segment is absent in Smad1 and produces a pronounced minimum in the Smad4 pLDDT profile (Figs. 7B and S6B). This mutant sequence also yielded no domain-swapped structures, indicating that deletion of this segment is insufficient to induce domain swapping in Smad4.

To summarize, local modifications in the MH1 and MH2 domains were insufficient to enable MH1-MH1 domain swaps in Smad4.

## Discussion

In this study, we performed high-throughput AF3 modeling of full-length Smad1 and Smad4 homotetramers bound to thousands of genomic DNA sequences. Within the structural framework of the homotetrameric Smad1-DNA complex, we identified two distinct conformational modes of the DNA-binding MH1 domains. The first conformation is characterized by intertwined (swapped) MH1 domains. Here, the N-terminal α1 helix of one subunit forms contacts with the α2, α3, and α4 helices of an adjacent subunit (Fig. 1A, C). The second conformation lacks these intermolecular swaps, forming intra-subunit contacts instead (Fig. 1B, D). Our simulations in the absence of DNA yielded no domain swaps (Fig. S3), indicating that this phenomenon is not an intrinsic property of the isolated protein but requires DNA binding. The structural topology of the Smad1 homotetramer is also sensitive to the GC-content of the underlying genomic sequence, as evidenced by a higher fraction of GC-poor than GC-rich sequences yielding domain-swapped structures (Fig. 2A).

The sensitivity of Smad1 domain swapping to GC-content in our simulations parallels the two distinct *in vivo* modes of Smad1-DNA recognition revealed by our statistical-mechanics and sequence-correlation analyses of MNChIP-seq peaks (Figs. 3 and 4). In GC-poor ESC genomic regions, Smad1 occupancy depends strongly on higher-order multi-nucleotide (*k*-mer) specificity rather than baseline nucleotide composition, even though the canonical `CAGAC` motif does not rank among the lowest-energy 5-mers (Fig. 3B, C). Conversely, in GC-rich dEN regions, local GC-content alone accounts for nearly all predictive power, and the lowest-energy 5-mers all contain CpG dinucleotides, with several of them ranking above the `GGC(GC|CG)` motif (Fig. 3B, C). Furthermore, pair correlation analysis shows that these two binding populations are distinguished by different nonconsensus repetitive DNA elements that we previously observed for other pluripotency TFs [34]: homopolymeric poly(A)/poly(T) tracts in GC-poor ESC peaks and gapped [`CNNNNNC`]/[`GNNNNNG`] repeats in GC-rich dEN peaks (Fig. 4). Together, these results suggest that the ability of the Smad1 homotetramer to adopt either domain-swapped or unswapped conformations depending on GC-content may facilitate its engagement with distinct genomic sequence environments during stem cell differentiation.

Comparative analysis of DNA-mediated Smad1 and Smad4 homotetramers revealed a key difference between them. While Smad4 forms a similar oligomeric structure (Fig. 5A), it exhibits little conformational variability and lacks MH1-MH1 domain swaps (Fig. 6A).

To identify the sequence determinants underlying the differential domain-swapping propensities of Smad1 and Smad4, we analyzed chimeric constructs, revealing the regulatory role of the intrinsically disordered linker (Fig. 7A). By modeling several Smad1/Smad4 chimeric sequences, we found that the Smad1 linker promotes the swapped conformation; replacing it with the Smad4 linker reduced the percentage of DNA sequences yielding domain-swapped structures from 36.6% to 18.8% (Fig. 7C). Conversely, introducing the Smad1 linker into Smad4 was insufficient to induce domain swapping, indicating that sequence variations in the linker alone cannot fully explain the propensity for domain swapping (Fig. 7C).

Rather than directly inducing the domain swap, the linker enables the coexistence of the swapped and unswapped structural populations through the formation of linker-MH2 contacts (Fig. 8). The linker also modulates the MH1-MH2 interfaces, which are less frequent in swapped structures than in unswapped structures (Fig. S13). Finally, local modifications within the MH1 or MH2 domains alone are insufficient to induce domain swaps in Smad4 (Fig. S6).

It is important to note that our structural conclusions are derived from AlphaFold 3 predictions. While this model has demonstrated high accuracy in predicting protein-DNA interactions [77–81], the identified MH1-MH1 domain swaps represent *in silico* models. They cannot fully account for the complex biochemical environment or solvent interactions present *in vivo* [48]. Consequently, while our computational analysis provides a structural framework for DNA-mediated TF oligomerization, physical validation is necessary. Techniques such as cryogenic electron microscopy (cryo-EM) or small-angle X-ray scattering (SAXS) will be needed to experimentally confirm the architecture of these predicted homo-oligomeric assemblies.

While such physical validation is essential, traditional structural techniques are inherently limited by low throughput. Our computational approach overcomes this bottleneck by enabling the rapid screening of thousands of protein-DNA complexes. Evaluating this large combinatorial space of varying genomic contexts and chimeric designs *in vitro* would be resource-intensive. By comprehensively mapping this space *in silico*, our models generate structural hypotheses and provide guidance for future physical experiments. Specifically, our results direct downstream structural studies toward the sequence variants, chimeric constructs, and GC-content conditions most likely to capture the dynamic conformational states of the TF oligomers [48].

Furthermore, the statistical power of our large-scale simulation dataset allows us to extract structural trends from the intrinsically disordered linker regions, which exhibit low pLDDT scores in AF3. Rather than treating these low scores solely as a lack of predictive confidence, we interpret them as a reflection of biophysical flexibility. By aggregating structural data across thousands of independent simulations, we identified features, such as the local pLDDT peaks associated with linker-MH2 contacts, that would be indistinguishable from noise in a small-scale study. This suggests that high-throughput AF3 simulations can map the regulatory role of intrinsically disordered regions when analyzed through statistical aggregation.

## Data availability

All raw AlphaFold 3 structural predictions (10,258 jobs; 51,290 models across 7 wild-type, chimeric, and mutant Smad constructs), precomputed MSA and structural template search outputs, construct definitions, and model-level metadata generated in this study are publicly available in Figshare+ at https://doi.org/10.25452/figshare.plus.33198648. Previously published human embryonic stem cell (ESC) and differentiated endoderm (dEN) MNChIP-seq data [10] are publicly available in the NCBI Gene Expression Omnibus (GEO) under accession number GSE61475. All genomic analyses used the human reference genome assembly hg19 (UCSC Genome Browser). Canonical wild-type human Smad1 and Smad4 protein sequences were obtained from UniProt under accession numbers Q15797 and Q13485, respectively.

## Supplementary data

Supplementary Data are available at NAR Online.

## Acknowledgement

We acknowledge financial support of the Israel Science Foundation (ISF).

We thank Ora Furman and David Gershelis for the helpful discussion.

During manuscript preparation, the authors used Claude AI and Google Gemini to improve the clarity and readability of the text. The authors reviewed and edited the output and take full responsibility for the content of the publication.

## Author contributions

M.P. and D.B.L. designed the study, performed AlphaFold 3 modelling and the data analysis, and wrote the manuscript (conceptualization, methodology, investigation, formal analysis, writing original draft and editing). H.O. developed the analytical formula for correlation function calculation (methodology). O.R. contributed to conceptual design and interpretation of the results (conceptualization). H.O. and O.R. commented on the manuscript. All authors approved the submitted version.

## References

1. Ptashne M. A genetic switch: phage lambda revisited. Cold Spring Harbor, N.Y.: Cold Spring Harbor Laboratory Press, 2004

2. Jacob F and Monod J. Genetic regulatory mechanisms in the synthesis of proteins. J Mol Biol 1961;3: 318–356. 10.1016/s0022-2836(61)80072-7

3. Bushnell DA, Westover KD, Davis RE et al. Structural basis of transcription: an RNA polymerase II-TFIIB cocrystal at 4.5 Angstroms. Science 2004;303: 983–988. 10.1126/science.1090838

4. Lin S and Riggs AD. The general affinity of lac repressor for E. coli DNA: implications for gene regulation in procaryotes and eucaryotes. Cell 1975;4: 107–111. 10.1016/0092-8674(75)90116-6

5. von Hippel PH, Revzin A, Gross CA et al. Non-specific DNA binding of genome regulating proteins as a biological control mechanism: I. The lac operon: equilibrium aspects. Proc Natl Acad Sci U S A 1974;71: 4808–4812. 10.1073/pnas.71.12.4808

6. Riggs AD, Bourgeois S, Newby RF et al. DNA binding of the repressor. J Mol Biol 1968;34: 365–368. 10.1016/0022-2836(68)90261-1

7. Ptashne M. Specific binding of the lambda phage repressor to lambda DNA. Nature 1967;214: 232–234. 10.1038/214232a0

8. Khetan S, Carroll BS and Bulyk ML. Multiple overlapping binding sites determine transcription factor occupancy. Nature 2025;646: 1001–1011. 10.1038/s41586-025-09472-3

9. Nago N and Kaplan A. Chromatin mechanics and regulatory protein function: insights from single-molecule force spectroscopy. Curr Opin Genet Dev 2026;99: 102481. 10.1016/j.gde.2026.102481

10. Tsankov AM, Gu H, Akopian V et al. Transcription factor binding dynamics during human ES cell differentiation. Nature 2015;518: 344–349. 10.1038/nature14233

11. ENCODE Project Consortium. An integrated encyclopedia of DNA elements in the human genome. Nature 2012;489: 57–74. 10.1038/nature11247

12. Whyte WA, Orlando DA, Hnisz D et al. Master transcription factors and mediator establish super-enhancers at key cell identity genes. Cell 2013;153: 307–319. 10.1016/j.cell.2013.03.035

13. Rhee HS and Pugh BF. Genome-wide structure and organization of eukaryotic pre-initiation complexes. Nature 2012;483: 295–301. 10.1038/nature10799

14. Kim J, Woo AJ, Chu J et al. A Myc network accounts for similarities between embryonic stem and cancer cell transcription programs. Cell 2010;143: 313–324.

15. Chen X, Xu H, Yuan P et al. Integration of External Signaling Pathways with the Core Transcriptional Network in Embryonic Stem Cells. Cell 2008;133: 1106–1117. 10.1016/j.cell.2008.04.043

16. Jolma A, Laverty KU, Fathi A et al. An expanded codebook of human transcription factor DNA-binding specificity. Nature 2026;657: 275–283. 10.1038/s41586-026-10798-9

17. Kumar DK, Jonas F, Jana T et al. Complementary strategies for directing in vivo transcription factor binding through DNA binding domains and intrinsically disordered regions. Mol Cell 2023;83: 1462–1473 e1465. 10.1016/j.molcel.2023.04.002

18. von Hippel PH. From “simple” DNA-protein interactions to the macromolecular machines of gene expression. Annu Rev Biophys Biomol Struct 2007;36: 79–105. 10.1146/annurev.biophys.34.040204.144521

19. Bintu L, Buchler NE, Garcia HG et al. Transcriptional regulation by the numbers: models. Curr Opin Genet Dev 2005;15: 116–124. 10.1016/j.gde.2005.02.007

20. Slattery M, Zhou T, Yang L et al. Absence of a simple code: how transcription factors read the genome. Trends Biochem Sci 2014;39: 381–399. 10.1016/j.tibs.2014.07.002

21. Jana Lang T, Brodsky S, Manadre W et al. Massively parallel binding assay (MPBA) reveals limited transcription factor binding cooperativity, challenging models of specificity. Nucleic Acids Res 2024. 10.1093/nar/gkae846

22. Jonas F, Carmi M, Krupkin B et al. The molecular grammar of protein disorder guiding genome-binding locations. Nucleic Acids Res 2023;51: 4831–4844. 10.1093/nar/gkad184

23. Ji W, Hachmo O, Barkai N et al. Design principles of transcription factors with intrinsically disordered regions. Elife 2025;14. 10.7554/eLife.104956

24. Bigman LS and Levy Y. Protein Diffusion Along Protein and DNA Lattices: Role of Electrostatics and Disordered Regions. Annu Rev Biophys 2023;52: 463–486. 10.1146/annurev-biophys-111622-091220

25. Rohs R, West SM, Sosinsky A et al. The role of DNA shape in protein-DNA recognition. Nature 2009;461: 1248–1253. 10.1038/nature08473

26. Teif VB. Predicting gene-regulation functions: lessons from temperate bacteriophages. Biophys J 2010;98: 1247–1256. 10.1016/j.bpj.2009.11.046

27. Kolomeisky AB. Physics of protein–DNA interactions: mechanisms of facilitated target search. Physical Chemistry Chemical Physics 2011;13: 2088–2095. 10.1039/c0cp01966f

28. Sela I and Lukatsky DB. DNA Sequence Correlations Shape Nonspecific Transcription Factor-DNA Binding Affinity. Biophysical Journal 2011;101: 160–166. 10.1016/j.bpj.2011.04.037

29. Afek A, Schipper JL, Horton J et al. Protein-DNA binding in the absence of specific base-pair recognition. Proc Natl Acad Sci U S A 2014;111: 17140–17145. 10.1073/pnas.1410569111

30. Afek A, Cohen H, Barber-Zucker S et al. Nonconsensus Protein Binding to Repetitive DNA Sequence Elements Significantly Affects Eukaryotic Genomes. PLoS Comput Biol 2015;11: e1004429. 10.1371/journal.pcbi.1004429

31. Afek A and Lukatsky DB. Genome-wide organization of eukaryotic preinitiation complex is influenced by nonconsensus protein-DNA binding. Biophys J 2013;104: 1107–1115. 10.1016/j.bpj.2013.01.038

32. Goldshtein M, Mellul M, Deutch G et al. Transcription Factor Binding in Embryonic Stem Cells Is Constrained by DNA Sequence Repeat Symmetry. Biophys J 2020;118: 2015–2026. 10.1016/j.bpj.2020.02.009

33. Mellul M, Lahav S, Imashimizu M et al. Repetitive DNA symmetry elements negatively regulate gene expression in embryonic stem cells. Biophys J 2022;121: 3126–3135. 10.1016/j.bpj.2022.07.011

34. Povolotskii M, Yehezkehely M, Ram O et al. Bimodal specificity of TF–DNA recognition in embryonic stem cells. Nucleic Acids Res 2025;53. 10.1093/nar/gkaf333

35. Horton CA, Alexandari AM, Hayes MGB et al. Short tandem repeats bind transcription factors to tune eukaryotic gene expression. Science 2023;381: eadd1250. 10.1126/science.add1250

36. Vidavski M, Brodsky S, Manadre W et al. Selective association of short tandem repeats with DNA-binding domains and intrinsically disordered regions of transcription factors. Cell Syst 2025;16: 101349. 10.1016/j.cels.2025.101349

37. Soldaini E, John S, Moro S et al. DNA Binding Site Selection of Dimeric and Tetrameric Stat5 Proteins Reveals a Large Repertoire of Divergent Tetrameric Stat5a Binding Sites. Mol Cell Biol 2000;20: 389–401. 10.1128/MCB.20.1.389-401.2000

38. Vyas P, Beno I, Xi Z et al. Diverse p53/DNA binding modes expand the repertoire of p53 response elements. Proceedings of the National Academy of Sciences 2017;114: 10624–10629. doi:10.1073/pnas.1618005114

39. Jumper J, Evans R, Pritzel A et al. Highly accurate protein structure prediction with AlphaFold. Nature 2021;596: 583–589. 10.1038/s41586-021-03819-2

40. Schweke H, Pacesa M, Levin T et al. An atlas of protein homo-oligomerization across domains of life. Cell 2024;187: 999–1010 e1015. 10.1016/j.cell.2024.01.022

41. Lukatsky DB, Shakhnovich BE, Mintseris J et al. Structural similarity enhances interaction propensity of proteins. J Mol Biol 2007;365: 1596–1606. 10.1016/j.jmb.2006.11.020

42. Lukatsky DB, Zeldovich KB and Shakhnovich EI. Statistically enhanced self-attraction of random patterns. Phys Rev Lett 2006;97: 178101. 10.1103/PhysRevLett.97.178101

43. Lukatsky DB and Shakhnovich EI. Statistically enhanced promiscuity of structurally correlated patterns. Phys Rev E Stat Nonlin Soft Matter Phys 2008;77: 020901. 10.1103/PhysRevE.77.020901

44. Jonas F, Navon Y and Barkai N. Intrinsically disordered regions as facilitators of the transcription factor target search. Nat Rev Genet 2025;26: 424–435. 10.1038/s41576-025-00816-3

45. Strugo N, Burstein C, Hossain SS et al. Intrinsically disordered regions facilitate target search to drive promoter selectivity by a yeast transcription factor. Nature Communications 2025;17: 523. 10.1038/s41467-025-67217-2

46. Zigdon I, Shoham A, Mindel V et al. Spatially resolved profiling of steroid nuclear receptors reveals a role for the disordered N-terminal domains in genome targeting and AP-1 interaction. Genome Res 2026;36: 1386–1402. 10.1101/gr.280896.125

47. Liu J, Perumal NB, Oldfield CJ et al. Intrinsic Disorder in Transcription Factors. Biochemistry 2006;45: 6873–6888. 10.1021/bi0602718

48. Hunter K, Brandt T, Guadalupe K et al. Rational design of disordered proteins for sequence–function investigation. Nature 2026;658: 250–259. 10.1038/s41586-026-10849-1

49. Vuzman D, Azia A and Levy Y. Searching DNA via a “Monkey Bar” Mechanism: The Significance of Disordered Tails. J Mol Biol 2010;396: 674–684. 10.1016/j.jmb.2009.11.056

50. Vuzman D and Levy Y. DNA search efficiency is modulated by charge composition and distribution in the intrinsically disordered tail. Proceedings of the National Academy of Sciences 2010;107: 21004–21009. doi:10.1073/pnas.1011775107

51. Vuzman D and Levy Y. Intrinsically disordered regions as affinity tuners in protein–DNA interactions. Molecular BioSystems(MBS) 2012;8: 47–57.10.1039/c1mb05273j

52. Bigman LS, Greenblatt HM and Levy Y. What Are the Molecular Requirements for Protein Sliding along DNA? The Journal of Physical Chemistry B 2021;125: 3119–3131. 10.1021/acs.jpcb.1c00757

53. BabuRajendran N, Palasingam P, Narasimhan K et al. Structure of Smad1 MH1/DNA complex reveals distinctive rearrangements of BMP and TGF-beta effectors. Nucleic Acids Res 2010;38: 3477–3488. 10.1093/nar/gkq046

54. Chacko BM, Qin BY, Tiwari A et al. Structural Basis of Heteromeric Smad Protein Assembly in TGF-β Signaling. Mol Cell 2004;15: 813–823. 10.1016/j.molcel.2004.07.016

55. Daly AC, Randall RA and Hill CS. Transforming Growth Factor β-Induced Smad1/5 Phosphorylation in Epithelial Cells Is Mediated by Novel Receptor Complexes and Is Essential for Anchorage-Independent Growth. Mol Cell Biol 2008;28: 6889–6902. 10.1128/mcb.01192-08

56. Grönroos E, Kingston IJ, Ramachandran A et al. Transforming Growth Factor β Inhibits Bone Morphogenetic Protein-Induced Transcription through Novel Phosphorylated Smad1/5-Smad3 Complexes. Mol Cell Biol 2012;32: 2904–2916. 10.1128/MCB.00231-12

57. Hata A, Lo RS, Wotton D et al. Mutations increasing autoinhibition inactivate tumour suppressors Smad2 and Smad4. Nature 1997;388: 82–87. 10.1038/40424

58. Korchynskyi O and ten Dijke P. Identification and Functional Characterization of Distinct Critically Important Bone Morphogenetic Protein-specific Response Elements in the Id1 Promoter*. J Biol Chem 2002;277: 4883–4891. 10.1074/jbc.M111023200

59. Lo RS, Chen YG, Shi Y et al. The L3 loop: a structural motif determining specific interactions between SMAD proteins and TGF-β receptors. The EMBO Journal 1998;17: 996–1005. 10.1093/emboj/17.4.996

60. Martin-Malpartida P, Batet M, Kaczmarska Z et al. Structural basis for genome wide recognition of 5-bp GC motifs by SMAD transcription factors. Nature Communications 2017;8: 2070. 10.1038/s41467-017-02054-6

61. Massagué J, Seoane J and Wotton D. Smad transcription factors. Genes Dev 2005;19: 2783–2810. 10.1101/gad.1350705

62. Miyazawa K, Itoh Y, Fu H et al. Receptor-activated transcription factors and beyond: multiple modes of Smad2/3-dependent transmission of TGF-β signaling. J Biol Chem 2024;300: 107256. 10.1016/j.jbc.2024.107256

63. Morikawa M, Koinuma D, Tsutsumi S et al. ChIP-seq reveals cell type-specific binding patterns of BMP-specific Smads and a novel binding motif. Nucleic Acids Res 2011;39: 8712–8727. 10.1093/nar/gkr572

64. Qin B, Lam SSW and Lin K. Crystal structure of a transcriptionally active Smad4 fragment. Structure 1999;7: 1493–1503. 10.1016/S0969-2126(00)88340-9

65. Qin BY, Chacko BM, Lam SS et al. Structural Basis of Smad1 Activation by Receptor Kinase Phosphorylation. Mol Cell 2001;8: 1303–1312. 10.1016/S1097-2765(01)00417-8

66. Nwanochie E and Uversky VN. Structure Determination by Single-Particle Cryo-Electron Microscopy: Only the Sky (and Intrinsic Disorder) is the Limit. International Journal of Molecular Sciences 2019;20. 10.3390/ijms20174186

67. Alderson TR and Kay LE. NMR spectroscopy captures the essential role of dynamics in regulating biomolecular function. Cell 2021;184: 577–595. 10.1016/j.cell.2020.12.034

68. Wu M and Lander GC. Present and Emerging Methodologies in Cryo-EM Single-Particle Analysis. Biophys J 2020;119: 1281–1289. 10.1016/j.bpj.2020.08.027

69. Bai X-C, McMullan G and Scheres SHW. How cryo-EM is revolutionizing structural biology. Trends Biochem Sci 2015;40: 49–57. 10.1016/j.tibs.2014.10.005

70. Kühlbrandt W. The Resolution Revolution. Science 2014;343: 1443–1444. doi:10.1126/science.1251652

71. Bennett MJ, Choe S and Eisenberg D. Domain swapping: entangling alliances between proteins. Proceedings of the National Academy of Sciences 1994;91: 3127–3131. doi:10.1073/pnas.91.8.3127

72. MacKinnon SS, Malevanets A and Wodak Shoshana J. Intertwined Associations in Structures of Homooligomeric Proteins. Structure 2013;21: 638–649. 10.1016/j.str.2013.01.019

73. IUPAC. Radius of gyration. In: Kaiser J and Chalk SJ (eds.), IUPAC Compendium of Chemical Terminology. International Union of Pure and Applied Chemistry (IUPAC), 2025

74. Meng EC, Goddard TD, Pettersen EF et al. UCSF ChimeraX: Tools for structure building and analysis. Protein Sci 2023;32: e4792. 10.1002/pro.4792

75. Ruiz L, Kaczmarska Z, Gomes T et al. Unveiling the dimer/monomer propensities of Smad MH1-DNA complexes. Computational and Structural Biotechnology Journal 2021;19: 632–646. 10.1016/j.csbj.2020.12.044

76. Madeira F, Madhusoodanan N, Lee J et al. The EMBL-EBI Job Dispatcher sequence analysis tools framework in 2024. Nucleic Acids Res 2024;52: W521–W525. 10.1093/nar/gkae241

77. Abramson J, Adler J, Dunger J et al. Accurate structure prediction of biomolecular interactions with AlphaFold 3. Nature 2024. 10.1038/s41586-024-07487-w

78. Bhargava Y, Rahman S and Wolberger C. A chromatin biology assessment of AlphaFold3. Proceedings of the National Academy of Sciences 2026;123: e2621340123. doi:10.1073/pnas.2621340123

79. Cui H, Wang Y, Fu Y et al. Precision in Predicting Protein–Nucleic Acid Complexes: Establishing a Benchmark Data Set and Comparative Metrics. Journal of Chemical Information and Modeling 2025;65: 9654–9671. 10.1021/acs.jcim.5c01372

80. Tang H and Wang J. Accurate site-specific folding via conditional diffusion based on AlphaFold3. Proceedings of the National Academy of Sciences 2025;122: e2521048122. doi:10.1073/pnas.2521048122

81. Ochoa S and Milam VT. Direct Modeling of DNA and RNA Aptamers with AlphaFold 3: A Promising Tool for Predicting Aptamer Structures and Aptamer-Target Interactions. ACS Synth Biol 2025;14: 3049–3064. 10.1021/acssynbio.5c00196

