## Supplementary Figures and Tables for "Intrinsically Disordered Regions Shape the Conformational Landscape of Transcription Factor Homo-oligomerization on DNA"

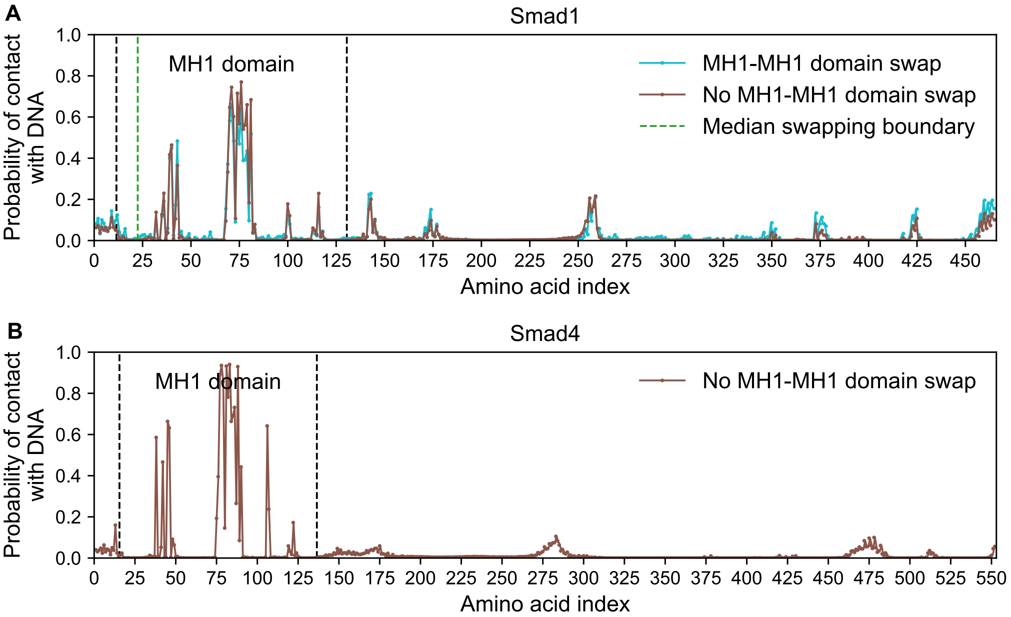


**Fig. S1. AF3 structure predictions with MH1-MH1 domain swaps exhibit fewer MH1-DNA contacts. (A)** Protein-DNA contact probability profiles for Smad1 amino acid residues, averaged over 2,474 structure predictions with MH1-MH1 domain swaps (cyan) and 10,388 predictions without swaps (brown). The dashed black lines delineate the MH1 domain residues (Pro12-Val130), and the dashed green line highlights the median position of the swapping boundary between Gln22 and Gly23. (**B**) Protein-DNA contact probability profiles of Smad4 amino acid residues, averaged over 12,415 structure predictions, none of which form MH1-MH1 domain swaps. The dashed black lines delineate the MH1 domain residues (Cys16-Val136).

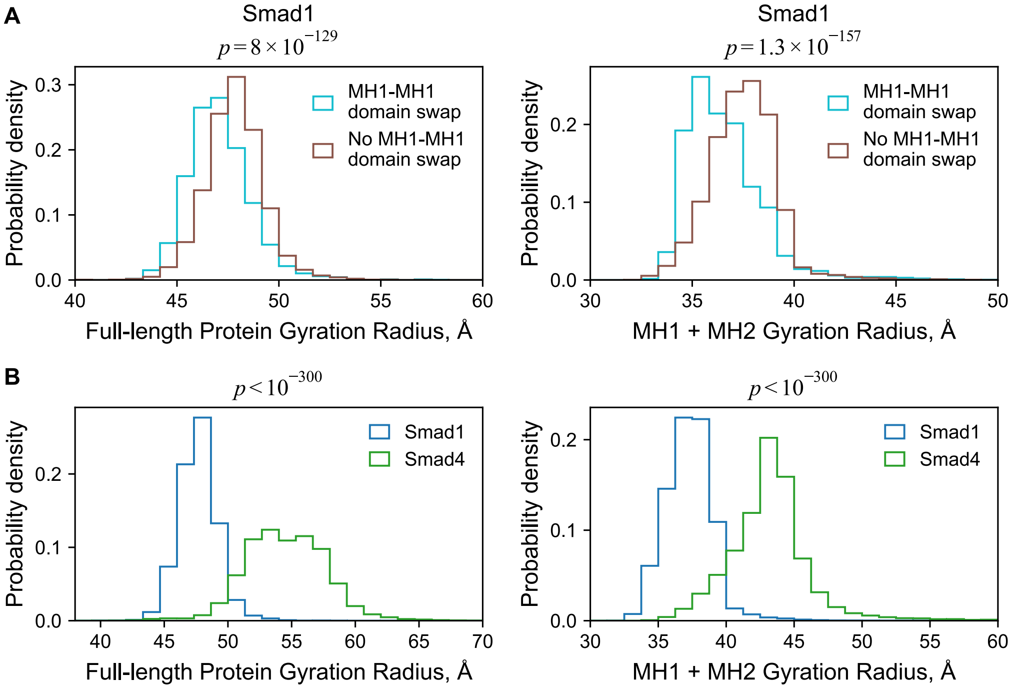


**Fig. S2. The Smad4 homotetramer exhibits a larger radius of gyration than the Smad1 homotetramer, and the Smad1 homotetrameric complexes with MH1-MH1 domain swaps have a smaller radius of gyration than the complexes without swaps. (A)** Radius of gyration distributions for Smad1 homotetramers with and without MH1-MH1 domain swaps, calculated as described in the Methods section over full-length proteins (left) and the structural domains only (right). The p-values were computed using the two-sample Kolmogorov-Smirnov (K-S) test. **(B)** Radius of gyration distributions for Smad1 and Smad4 homotetramers, calculated over full-length proteins (left) and the structural domains only (right). The p-values were computed using the two-sample Kolmogorov-Smirnov (K-S) test to compare predictions with Smad1 and Smad4 homotetramers.

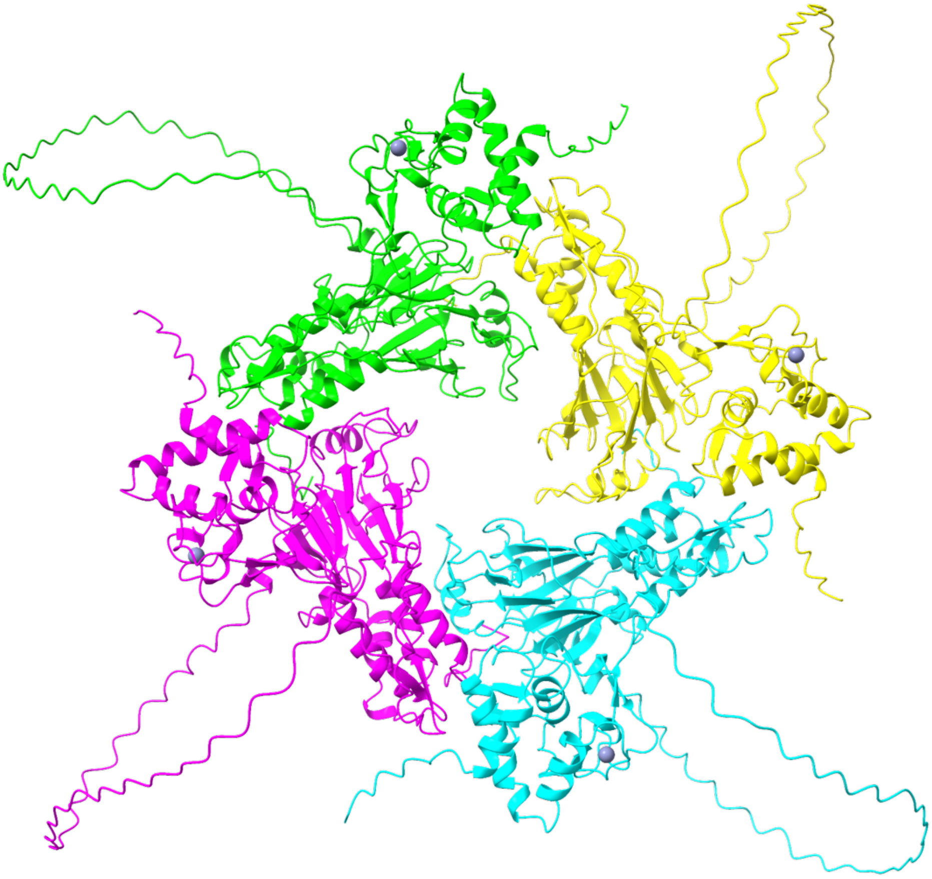

**Fig. S3. The Smad1 homotetramer forms no MH1-MH1 domain swaps in the absence of DNA.** An example of a predicted Smad1 homotetramer structure without DNA.

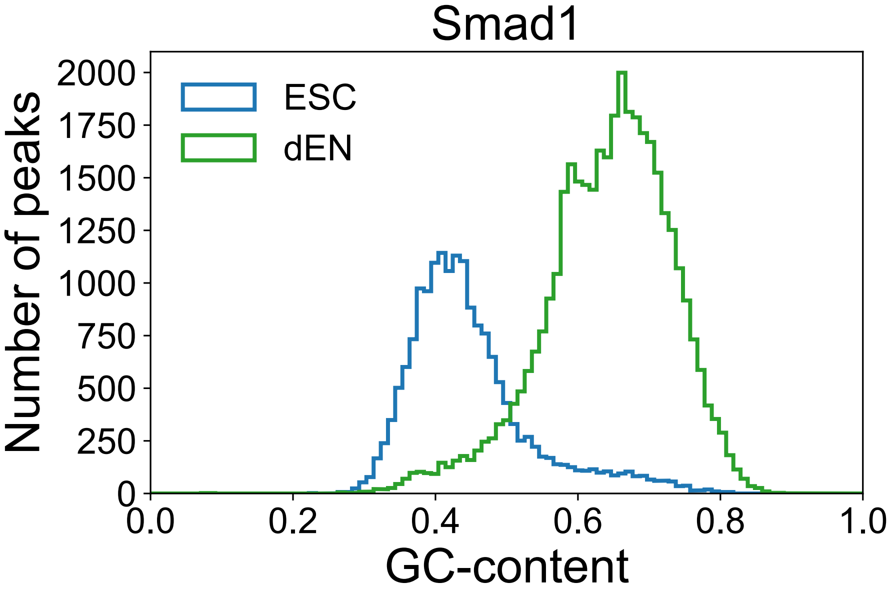



**Fig. S4. Smad1 exhibits bimodal binding specificity upon differentiation from ESCs to dEN.** Histogram of the GC-content distribution of MNChIP-seq peaks for Smad1 in ESCs and dEN.

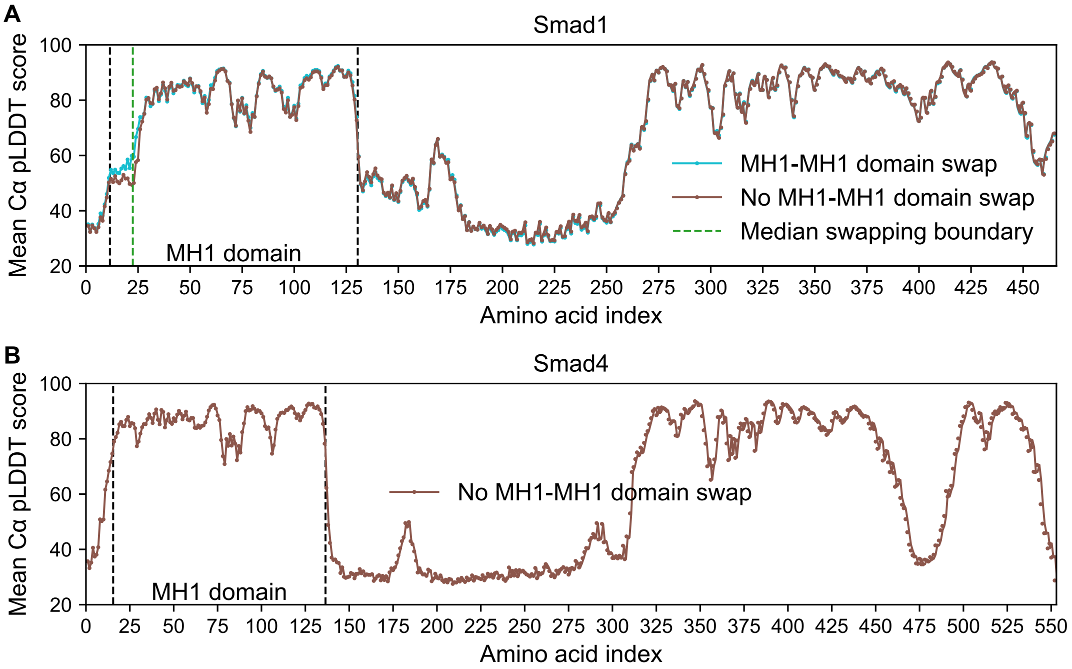


**Fig. S5. AF3 structure predictions with MH1-MH1 domain swaps exhibit higher pLDDT scores in the swapped segment. (A)** Alpha-carbon pLDDT score profiles for Smad1 amino acid residues, averaged over 2,474 structure predictions with MH1-MH1 domain swaps (cyan) and 10,388 predictions without swaps (brown). The dashed black lines delineate the MH1 domain residues (Pro12-Val130), and the dashed green line highlights the median position of the swapping boundary between Gln22 and Gly23. (**B**) Alpha-carbon pLDDT score profiles of Smad4 amino acid residues, averaged over 12,415 structure predictions, none of which form MH1-MH1 domain swaps. The dashed black lines delineate the MH1 domain residues (Cys16-Val136).

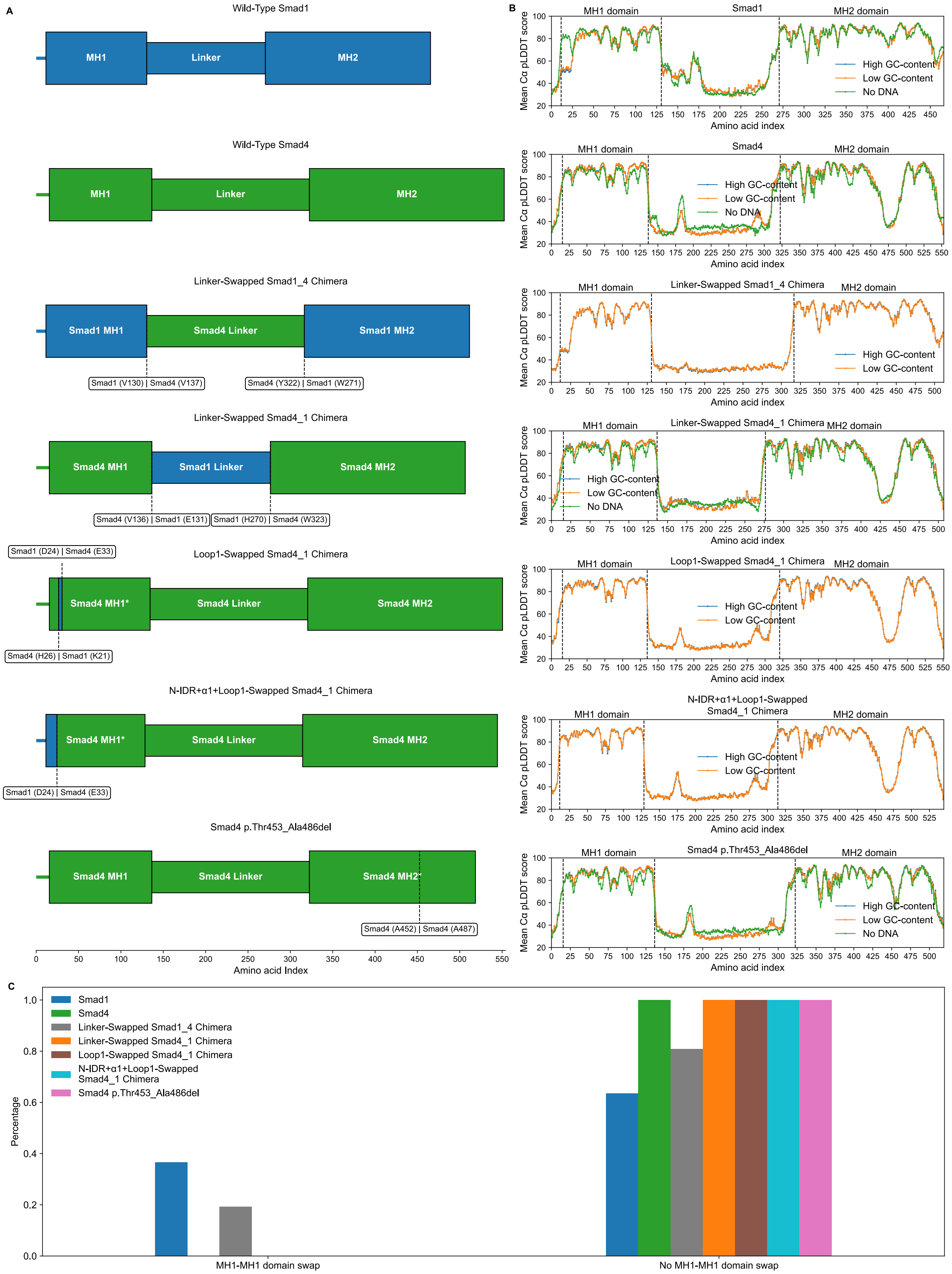


**Fig. S6. Linker replacement in Smad1 reduces its propensity to form MH1-MH1 domain swaps; the replacements of the linker, loop1 alone, or the combination of the N-terminal IDR (N-IDR), α1 helix, and loop1 in Smad4, as well as the deletion of the low-pLDDT region in its MH2 domain, are insufficient to induce MH1-MH1 domain swaps. (A)** Schematic representation of the linker-swapped Smad1_4, linker-swapped Smad4_1, loop1-swapped Smad4_1, (N-IDR + α1 + loop1)-swapped Smad4_1 chimera sequences, and the Smad4 p.Thr453_Ala486del mutant sequence, composed of wild-type Smad1 and Smad4. Segments taken from wild-type

Smad1 and Smad4 are shown in blue and green, respectively. The dashed lines mark the splice sites, and the adjacent text boxes indicate the boundary amino acid residues in the wild-type Smad1/4 numbering. **(B)** Alpha-carbon pLDDT score profiles of amino acid residues, averaged over structure predictions with GC-rich DNA (blue), GC-poor DNA (orange), and predictions without DNA (green). The first two dashed lines delineate the MH1 domain residues, and the third line marks the start of the MH2 domain. **(C)** Percentage of the tested DNA sequences with at least one predicted MH1-MH1 domain swap in wild-type Smad1, wild-type Smad4, the chimeras, and the mutant versus percentage of the sequences with zero predicted swaps.

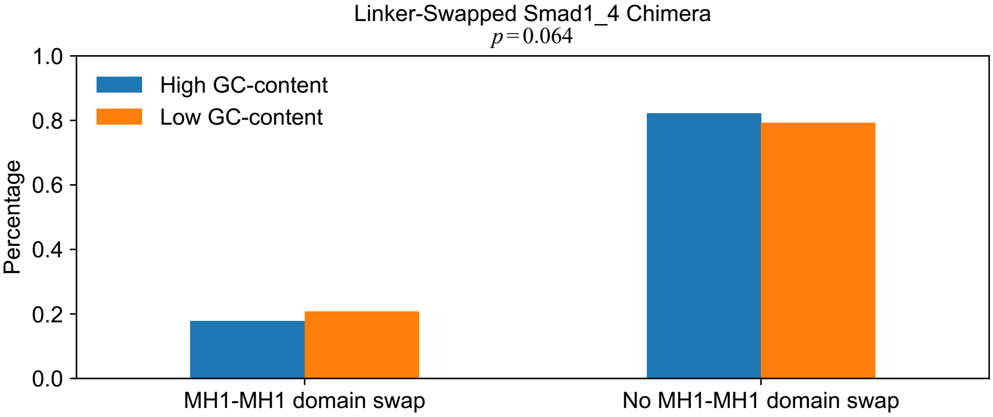


**Fig. S7. Linker replacement in Smad1 nearly abolishes the sensitivity of MH1-MH1 domain swapping to GC-content.** Percentage of the tested DNA sequences with at least one predicted MH1-MH1 domain swap in the linker-swapped Smad1_4 chimeric homotetramer versus the percentage of the sequences with zero predicted swaps. The percentage was calculated separately for the GC-rich (blue) and GC-poor (orange) sequences. The p-value was calculated using Pearson's chi-squared test with Yates’ correction.

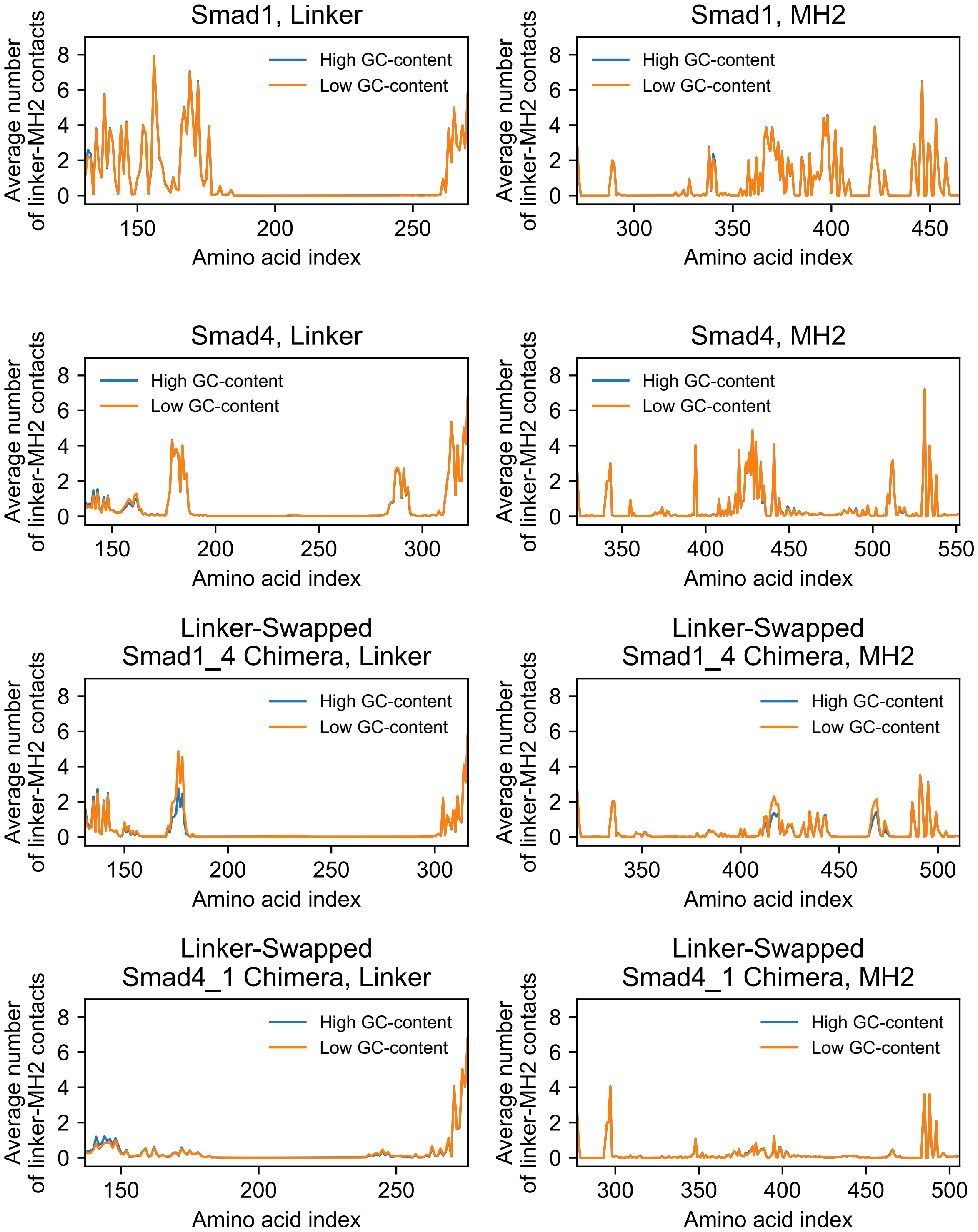



**Fig. S8. The number of linker-MH2 contacts in the linker-swapped Smad1_4 chimera is sensitive to GC-content.** (Left) Average number of intra- and intermolecular linker-MH2 contacts per amino acid residue of the linker, calculated for AF3 structure predictions of homotetrameric Smad complexes with GC-rich (blue line) and GC-poor (orange line) genomic DNA sequences. (Right) Same as left, but with the number of linker-MH2 contacts calculated per amino acid residue of the MH2 domain instead of the linker.

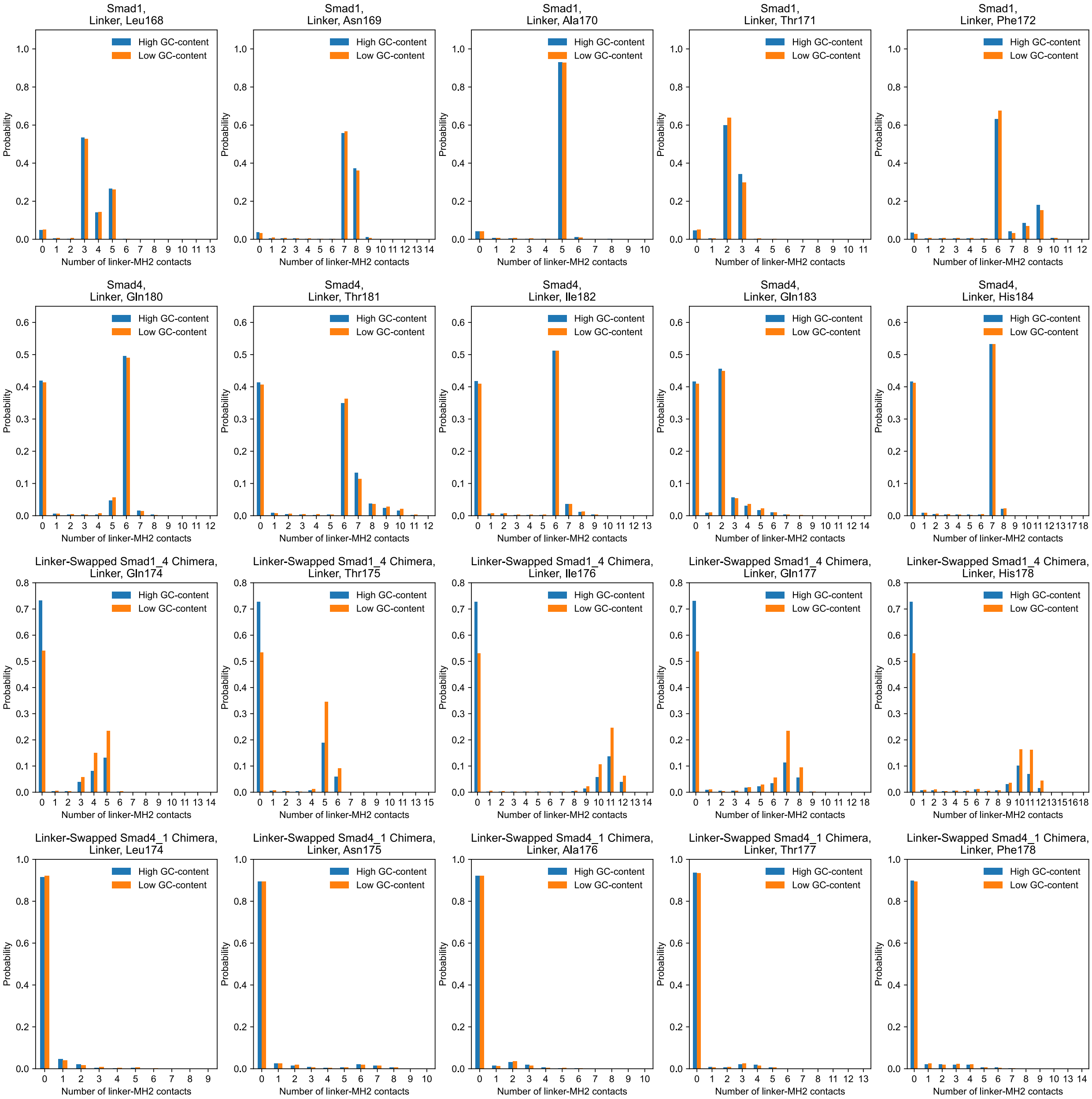


**Fig. S9. Linker-MH2 contact distributions at the β-sheet interface depend on GC-content only in the linker-swapped Smad1_4 chimera.** Distributions of linker-MH2 contact numbers for the amino acid residues of the linker shown in Fig. 8C, calculated for AF3 structure predictions of homotetrameric Smad complexes with GC-rich (blue line) and GC-poor (orange line) genomic DNA sequences.

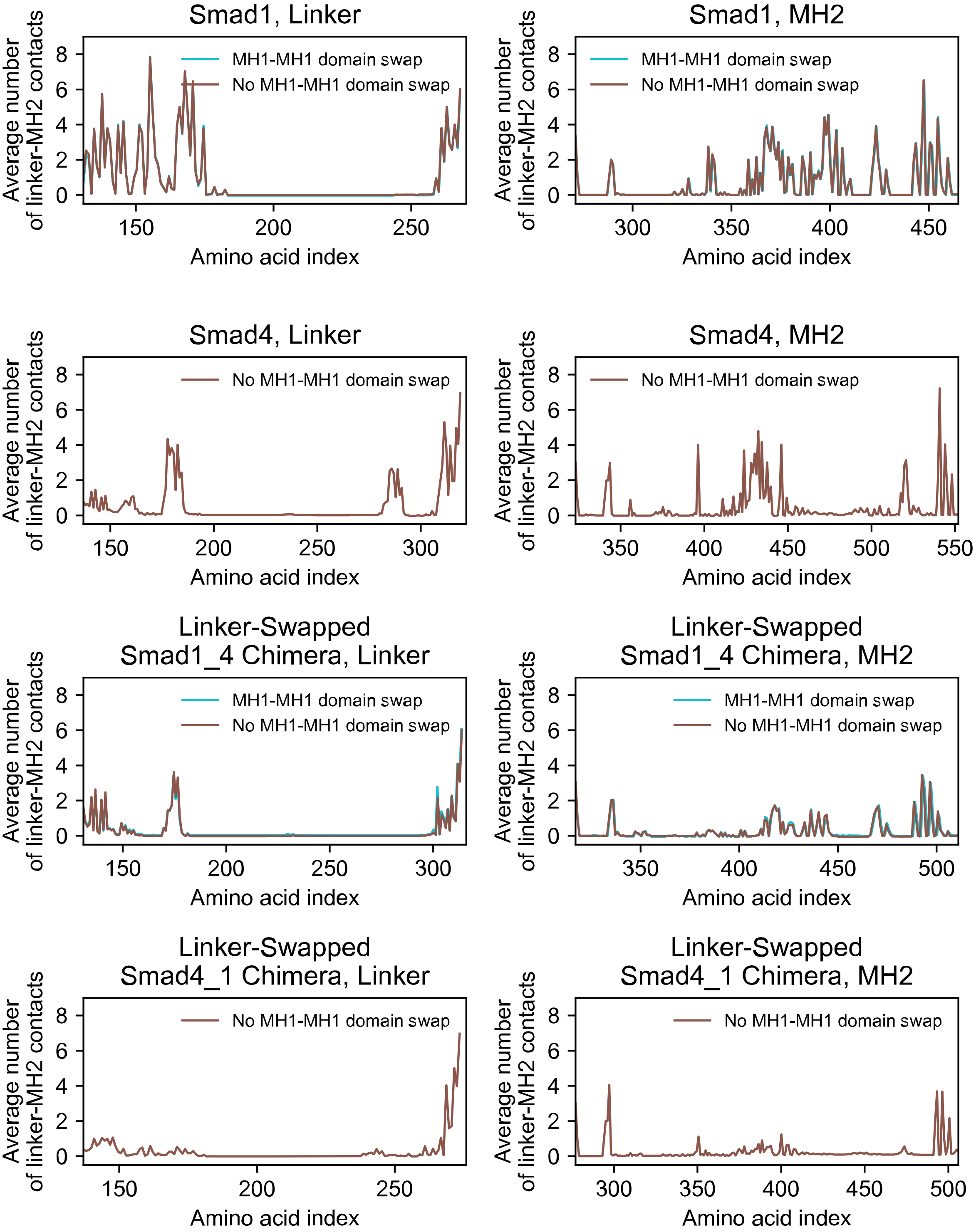


**Fig. S10. The number of linker-MH2 contacts is weakly associated with MH1-MH1 domain swapping.** (Left) Average number of intra- and intermolecular linker-MH2 contacts per amino acid residue of the linker, calculated for AF3 structure predictions of homotetrameric Smad complexes with MH1-MH1 domain swaps (cyan line) and without MH1-MH1 domain swaps (brown line). (Right) Same as left, but with the number of linker-MH2 contacts calculated per amino acid residue of the MH2 domain instead of the linker.

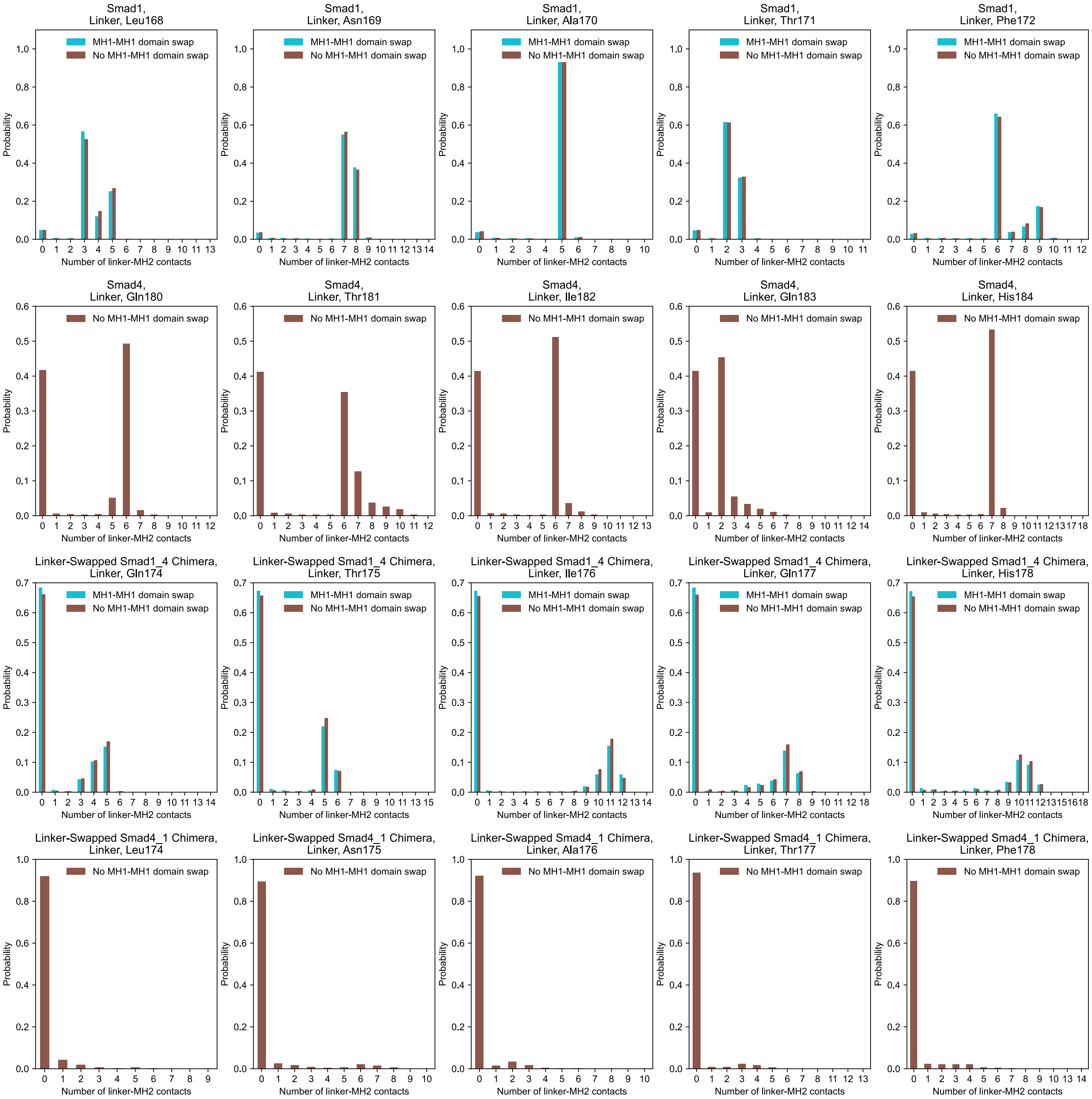


**Fig. S11. Linker-MH2 contact distributions at the β-sheet interface are nearly identical in structures with and without MH1-MH1 domain swaps.** Distributions of linker-MH2 contact numbers for the amino acid residues of the linker shown in Fig. 8C, calculated for AF3 structure predictions of homotetrameric Smad complexes with MH1-MH1 domain swaps (cyan line) and without MH1-MH1 domain swaps (brown line).

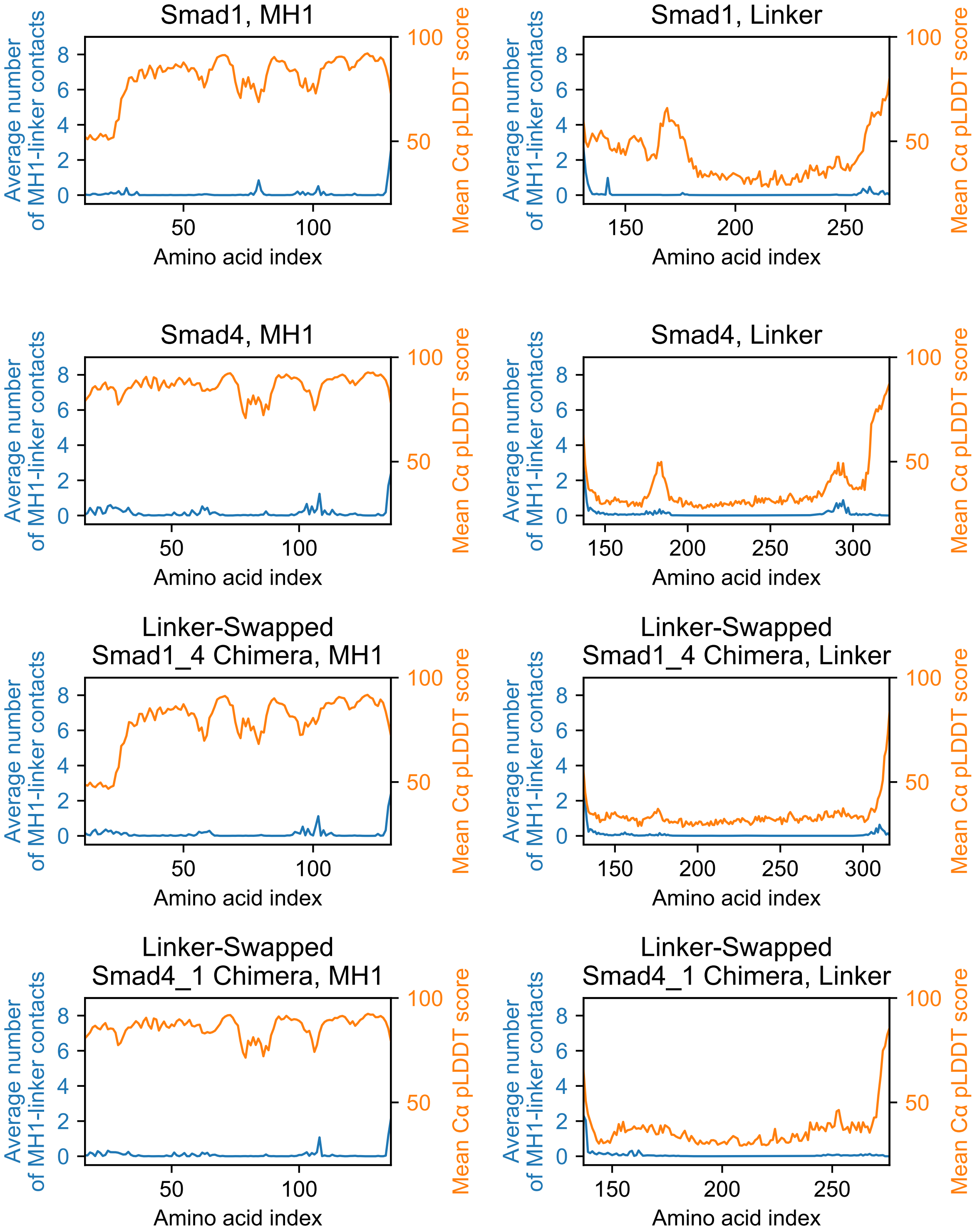


**Fig. S12. The disordered linkers and MH1 domains form almost no contacts across wild-type and chimeric Smad complexes.** (Left) Average number of intra- and intermolecular MH1-linker contacts per amino acid residue of the MH1 domain (blue line), plotted together with the average pLDDT score of the corresponding alpha-carbon (orange line). (Right) Same as left, but with the number of MH1-linker contacts calculated per amino acid residue of the linker instead of MH1 domain.

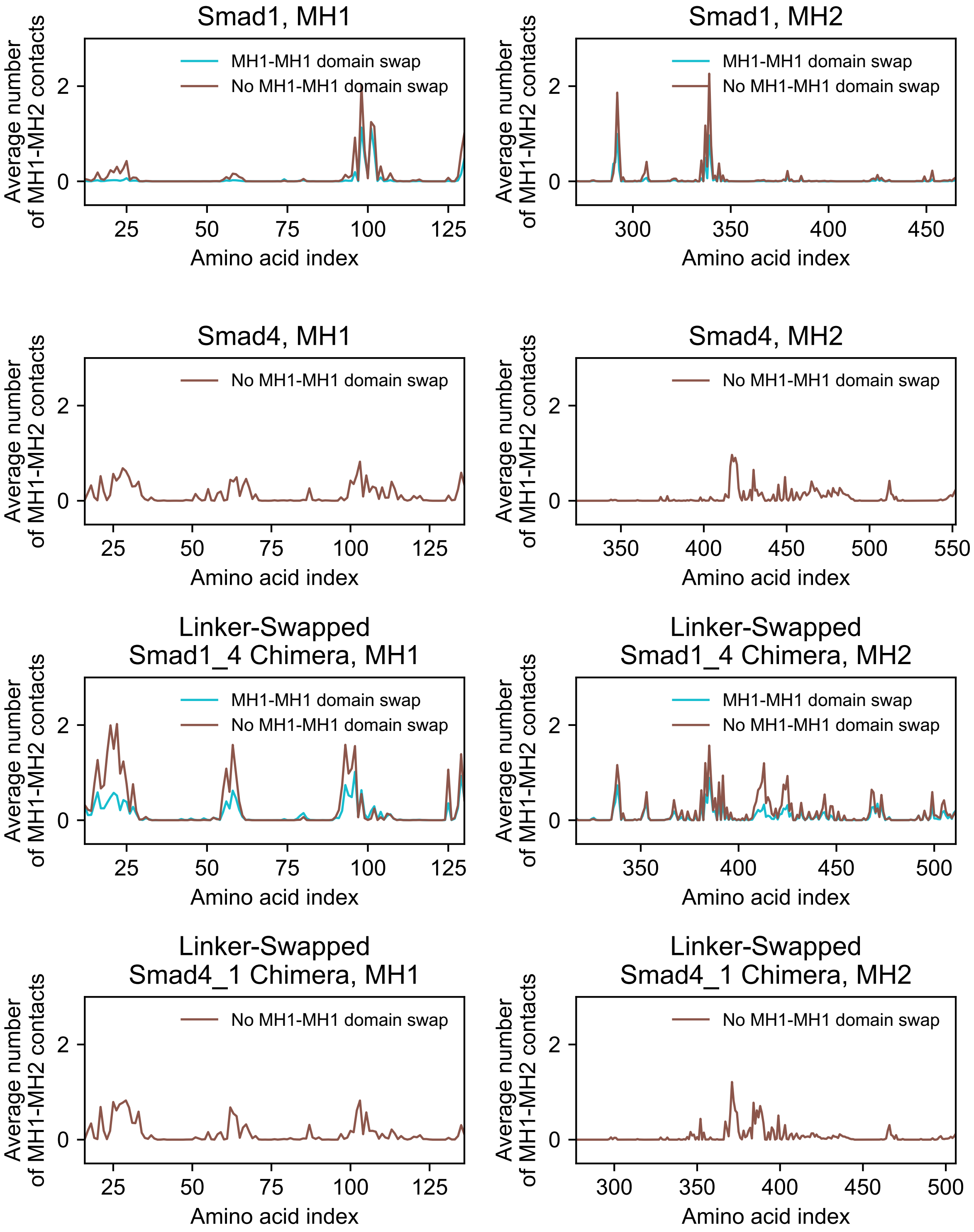


**Fig. S13. The linker-swapped Smad1_4 chimera forms more MH1-MH2 contacts than wild-type Smad1, with the highest contact density observed in complexes without MH1-MH1 domain swaps.** (Left) Average number of intra- and intermolecular MH1-MH2 contacts per amino acid residue of the MH1 domain, calculated for AF3 structure predictions of homotetrameric Smad complexes with MH1-MH1 domain swaps (cyan line) and without MH1-MH1 domain swaps (brown line). (Right) Same as left, but with the number of MH1-MH2 contacts calculated per amino acid residue of the MH2 domain instead of the MH1 domain.

**Table S1. Discarded structure statistics for different homomers and DNA sequence types.**

| Homomer | DNA Class | Total structures | AF3-labeled clashed structures | AF3-labeled clashed structures % | MH1-MH1 clashed structures | MH1-MH1 clashed structures % |
|---|---|---|---|---|---|---|
| Smad1 | GC-rich | 8730 | 401 | 4.59% | 109 | 1.25% |
| Smad1 | GC-poor | 5000 | 264 | 5.28% | 94 | 1.88% |
| Smad1 | No DNA | 25 | 0 | 0.00% | 0 | 0.00% |
| Smad4 | GC-rich | 8730 | 679 | 7.78% | 119 | 1.36% |
| Smad4 | GC-poor | 5000 | 435 | 8.70% | 82 | 1.64% |
| Smad4 | No DNA | 25 | 0 | 0.00% | 0 | 0.00% |
| Linker-swapped Smad1_4 chimera | GC-rich | 8730 | 315 | 3.61% | 138 | 1.58% |
| Linker-swapped Smad1_4 chimera | GC-poor | 5000 | 203 | 4.06% | 107 | 2.14% |
| Linker-swapped Smad4_1 chimera | GC-rich | 1250 | 58 | 4.64% | 14 | 1.12% |
| Linker-swapped Smad4_1 chimera | GC-poor | 1250 | 68 | 5.44% | 13 | 1.04% |
| Linker-swapped Smad4_1 chimera | No DNA | 25 | 0 | 0.00% | 0 | 0.00% |
| loop1-swapped Smad4_1 chimera | GC-rich | 1250 | 82 | 6.56% | 20 | 1.60% |
| loop1-swapped Smad4_1 chimera | GC-poor | 1250 | 110 | 8.80% | 18 | 1.44% |
| N-IDR+alpha1+ loop1-swapped Smad4_1 chimera | GC-rich | 1250 | 95 | 7.60% | 19 | 1.52% |
| N-IDR+alpha1+ loop1-swapped Smad4_1 chimera | GC-poor | 1250 | 76 | 6.08% | 24 | 1.92% |
| Smad4 p.Thr453_Ala486del | GC-rich | 1250 | 39 | 3.12% | 11 | 0.88% |
| Smad4 p.Thr453_Ala486del | GC-poor | 1250 | 41 | 3.28% | 9 | 0.72% |
| Smad4 p.Thr453_Ala486del | No DNA | 25 | 0 | 0.00% | 0 | 0.00% |
